# Transforming innate odor values into state-dependent behavioral decisions

**DOI:** 10.64898/2026.12.21.775954

**Authors:** Yoshiaki S. Kato, Kento Nakamura, Makoto Someya, Bor-Wei Cherng, Dai Yanagihara, Hokto Kazama

## Abstract

Animals select appropriate actions based on the value of sensory cues while modulating their execution according to internal state. However, how innate sensory value and internal state interact to guide action remains unclear. Here, by recording comprehensively across higher olfactory centers in *Drosophila*—the lateral horn and superior neuropils—we identify “sensorimotor” and “state” neurons mediating value-specific action selection. Sensorimotor neurons are jointly tuned to odor value and behavioral outcome, serving to drive or suppress value-matched behavior. In contrast, state neurons predict and bias subsequent decisions in an odor value-dependent manner. Connectome analysis and a spiking network model show that specific types of sensorimotor and state neurons converge on mutually inhibitory, flip-flop circuit motifs, providing a mechanism linking internal state and action execution. Together, these results reveal a coordinated neuronal ensemble that transforms innate odor value into behavioral decisions, offering a tractable model for understanding flexible sensorimotor computations.

## Introduction

Upon sampling an environmental cue, an animal simultaneously confronts two layers of behavioral choice: selecting an appropriate action from its repertoire and deciding whether or not to execute that action at each moment. These degrees of freedom allow animals to exhibit variable responses even to repeatedly presented identical stimuli^1–4^. This variability is a universal feature of behavior observed from invertebrates to mammals, and thought to originate in fluctuating internal states reflected in dynamically modulated neural activity^5–9^. However, the computations and circuits that integrate internal states to transform sensory value into action selection and execution are poorly understood. In particular, as most previous studies on sensorimotor transformations have focused on learned tasks examining acquired links between arbitrary sensory cues and behaviors^10–14^, the built-in sensorimotor computations underlying innate behaviors remain underexplored.

The innate olfactory behavior of *Drosophila melanogaster* offers a unique opportunity to address this question. *Drosophila* chooses to approach or avoid odors depending on their intrinsic value^15–17^. This behavior is further shaped by physiological and behavioral states^18–23^, and flies can decide whether to act at all in response to odors^22,23^. The wiring of central circuits, including that of the olfactory system, has been characterized at the level of individual synapses^24–26^, providing a platform for dissecting circuit mechanisms underlying computations. Furthermore, the application of genetic tools to this compact brain enables comprehensive neural recording at single-cell resolution^27–30^. We and others recently found that distinct subcircuits within the lateral horn (LH), one of the second olfactory centers, evaluate innate odor values^30,31^. However, where and how this odor value information is transformed into appropriate behavioral outputs remain unknown.

Here we investigate this problem by recording and manipulating neurons in the LH and its downstream targets, the superior lateral protocerebrum (SLP) and superior medial protocerebrum (SMP) (together, the superior neuropils, SNP)^32^ (Figure 1A–C). Although the SNP has been implicated in sensorimotor transformation^33,34^, its function has not been well established due to difficulties in systematic recording from this hierarchically deep neuronal layer lacking distinct structural features. By combining population imaging across the entire LH and SNP neurons, cell type-specific optogenetics, and connectome analysis with circuit modeling, we identify two functionally distinct neuronal populations that together implement value-dependent action selection: sensorimotor neurons, which drive or suppress approach and avoidance in real time, and state neurons, which predict and bias the next decision.

**Figure 1.**
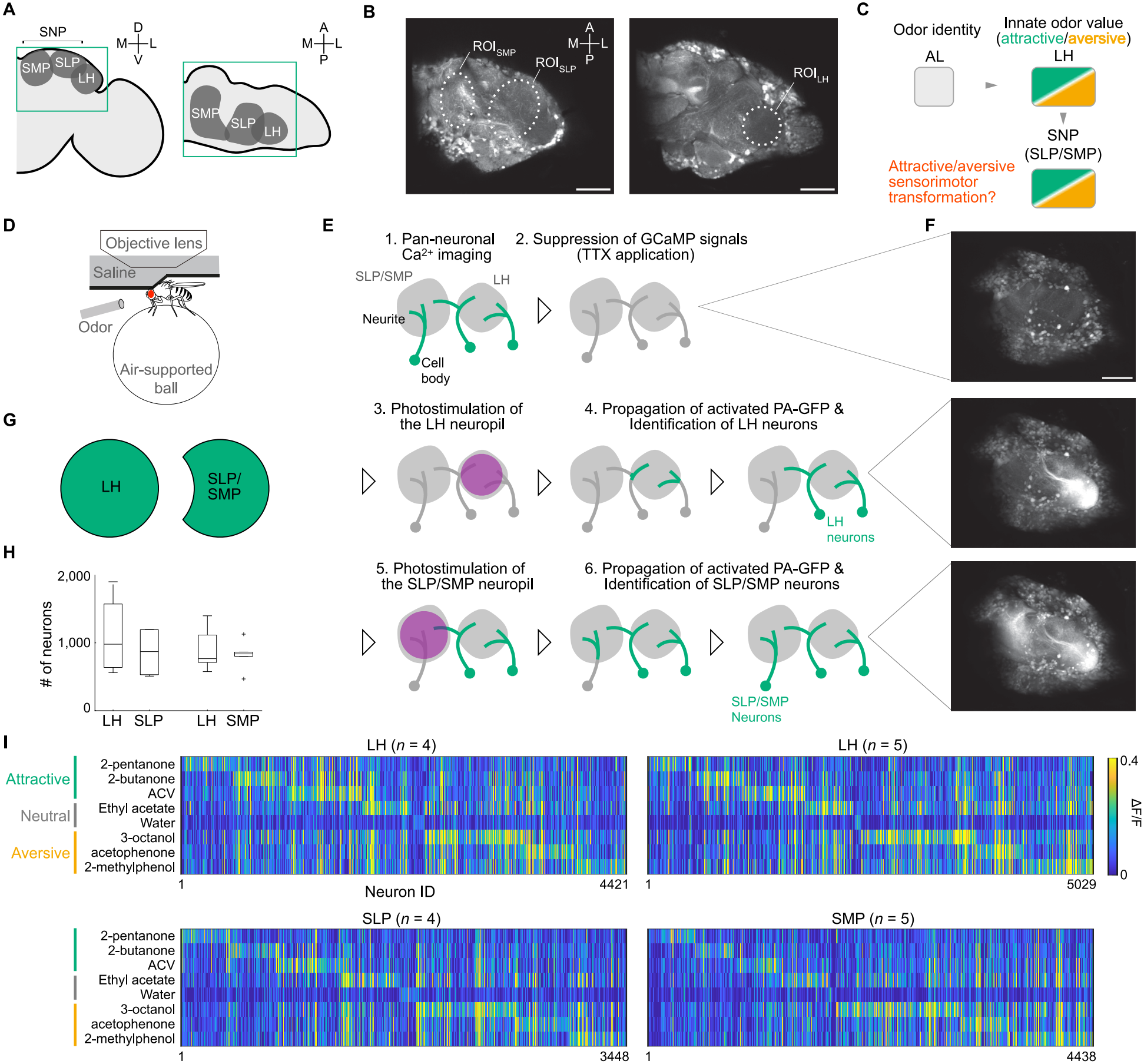
Comprehensive recording from LH and SNP neurons in behaving flies. **A**, Schematics of the *Drosophila* hemibrain in anterior view (left) and dorsal view (right). Green rectangles correspond to the imaged region in this study. D: dorsal, V: ventral, M: medial, L: lateral, A: anterior, P: posterior. **B**, Representative images of GCaMP6s signals during imaging. Dotted circles correspond to ROIs for photoactivation of PA-GFP in the LH, SLP, and SMP. Scale bar represents 50 μm. **C**, Schematics of the fly olfactory circuit. **D**, Setup for simultaneous volumetric Ca^2+^ imaging and behavioral recording. **E**, Schematics of experimental procedures for recording and subsequent sequential labeling of LH and SNP neurons. **F**, Orthogonal-projection images of green fluorescent signals in a hemibrain before photostimulation (top), after photostimulation in the LH (middle), and after photostimulation in the SMP (bottom). **G**, Schematics illustrating LH and SLP/SMP neurons labeled in (E). **H**, Number of neurons labeled in (E). *n* = 4 for LH/SLP flies and *n* = 5 for LH/SMP flies. **I**, Time- and trial-averaged responses of LH and SLP/SMP neurons to three aversive (2-methylphenol, acetophenone, and 3-octanol), two neutral (Ethyl acetate and water), and three attractive (ACV, 2-butanone, and 2-pentanone) odors. Scale bars in (B) and (F) represent 50 μm.

## Results

### Comprehensive recording from LH and SNP neurons in behaving flies

We recorded the activity of entire neuronal populations in the LH and SNP at single cell resolution from behaving flies by applying a modified version of our recently established method^30^ (Figure 1D–F, Supplementary Figure 1). A key challenge was the identification of LH and SNP neurons because the variable positions of neuronal cell bodies relative to the neuropil preclude cellular identification based on location alone. To overcome this problem, we took a two-step approach in which we first imaged the activity of all the cell bodies in the dorsal part of the brain with two-photon Ca^2+^ imaging and then used a photo-labelling technique to identify LH and SNP neurons post hoc. We utilized a fly strain that pan-neuronally expresses three molecules; GCaMP6s for Ca^2+^ imaging^35^, photoactivatable GFP (PA-GFP) for cell labeling^36,37^, and nuclear-localized mCherry for cell body identification. To detect PA-GFP signals against the GCaMP background, after collecting odor responses with Ca^2+^ imaging, we added tetrodotoxin (TTX) to silence neuronal activity and reduce the baseline GCaMP fluorescence. We then photoactivated PA-GFP in the LH neuropil with a pulsed laser after which the photoactivated PA-GFP propagated to cell bodies over time, specifically labeling LH neurons (Figure 1E,F, Supplementary Figure 1A–D). We repeated this procedure a second time, photoactivating PA-GFP in the SLP or SMP neuropil during the second cycle to label neurons in these regions (Figure 1E,F, Supplementary Figure 1E,F); neurons newly labeled in the second cycle correspond to SLP/SMP neurons (Figure 1G, Supplementary Figure 1D,F). Using this approach, we recorded the activity of approximately one thousand LH and SNP neurons per fly in response to three aversive, two neutral, and three attractive odors, whose values were determined through behavioral experiments (Figure 1H,I, Supplementary Figure 2A–C)^17^.

### LH and SNP neurons encode odor, behavior, and mix of the two

To investigate how LH and SNP neurons represent odor and behavioral information, we fit an encoding model that predicts the activity of each neuron (Supplementary Figure 3). The model includes regressors for odors with three different values (attractive, neutral, and aversive) and three behavioral variables (forward velocity, left and right turning speed) (Supplementary Figure 3A). Prediction accuracy of the model (cross-validated R^2^) exceeded that of the permutation null distribution in the majority of neurons in both regions (Supplementary Figure 3B). To dissociate how much of the variance of data explained by the model was attributable to odor versus behavior, we computed the uniquely explained variance (UEV) of each variable group as the loss in prediction accuracy when each group of regressors was removed from the full model (UEV_odor_ and UEV_behavior_; see Methods). Individual neurons varied widely in their relative weighting of the two variables (Supplementary Figure 3C), from which we determined the fractions of neurons that encode odor, behavior, both (mixed) or neither (see Methods). Odor-, behavior- and mixed-encoding neurons were all present in both regions, with mixed-encoding neurons appearing as frequently as odor-encoding neurons (Supplementary Figure 3D,E). The two regions were largely similar except that aversive odor information was more strongly represented in the LH (Supplementary Figure 3F). Thus, a substantial fraction of neurons in both the LH and SNP jointly encode odor and behavior, raising the possibility that LH and/or SNP transform odor value into behavioral output.

### SMP neurons with similar tuning exhibit tighter co-fluctuations

While the LH and the SNP showed similar functional composition of neurons (Supplementary Figure 3), the functional relationship between neurons was different between regions. We computed tuning similarity (signal correlation) and the degree of trial-to-trial co-fluctuations (noise correlation) between neuron pairs (Supplementary Figure 4A,B). We then quantified the relationship between signal and noise correlations by calculating the “signal-to-noise correlation slope”, which reflects how strongly tuning similarity predicts trial-to-trial co-fluctuation. The slope was obtained by fitting a linear function to the distribution of signal and noise correlations across all neuron pairs in each region (Supplementary Figure 4C). The slope was significantly larger in the SMP than in the LH with no difference between the SLP and LH (Supplementary Figure 4D). These results indicate that similarly tuned neurons co-fluctuate more strongly in the SMP, potentially providing a more reliable drive to downstream targets (Supplementary Figure 4E).

### The LH and SNP house value-specific sensorimotor and anti-sensorimotor neurons

We sought to identify sensorimotor neurons that transform odor signals into a command to execute walking behavior. Because the SLP and SMP encoded odor and behavioral information similarly (Supplementary Figure 3), differing only in the signal-to-noise correlation slope (Supplementary Figure 4), we pooled the two regions and hereafter analyzed the data in the SNP together. To standardize the behavioral initial condition, we focused on trials in which the baseline walking speed was below a threshold (mostly stationary) prior to odor application (Supplementary Figure 2D). We observed that upon application of odors, flies either did or did not initiate walking (Figure 2A). We refer to responding trials as “walking trials” and non-responding trials as “non-walking trials”. We hypothesized that sensorimotor neurons would exhibit the following characteristics. First, because the LH contains odor-encoding neurons selective for attractive or aversive odors^31^, sensorimotor neurons would also show odor value selectivity to connect to appropriate behaviors. Second, they should respond strongly to odors only in walking trials to contribute to the execution of behavior. These response patterns can be clarified by comparing the responses of putative attractive odor-encoding neurons, attractive sensorimotor neurons, and behavior-encoding neurons (Figure 2B). Attractive odor-encoding neurons should respond to attractive odors, but not to aversive odors. In addition, their activity should not differ between walking and non-walking trials, as they are expected to exclusively encode odor information (Figure 2B, top). By contrast, behavior-encoding neurons should increase their activity during walking trials for both attractive and aversive odors, as they are expected to encode behavior regardless of odor value (Figure 2B, middle). Finally, attractive sensorimotor neurons should respond only in walking trials in response to attractive odors but not to aversive odors, linking attractive odors to behavioral execution (Figure 2B, bottom). Similarly, we expect aversive sensorimotor neurons to respond selectively to aversive odors only in walking trials.

**Figure 2.**
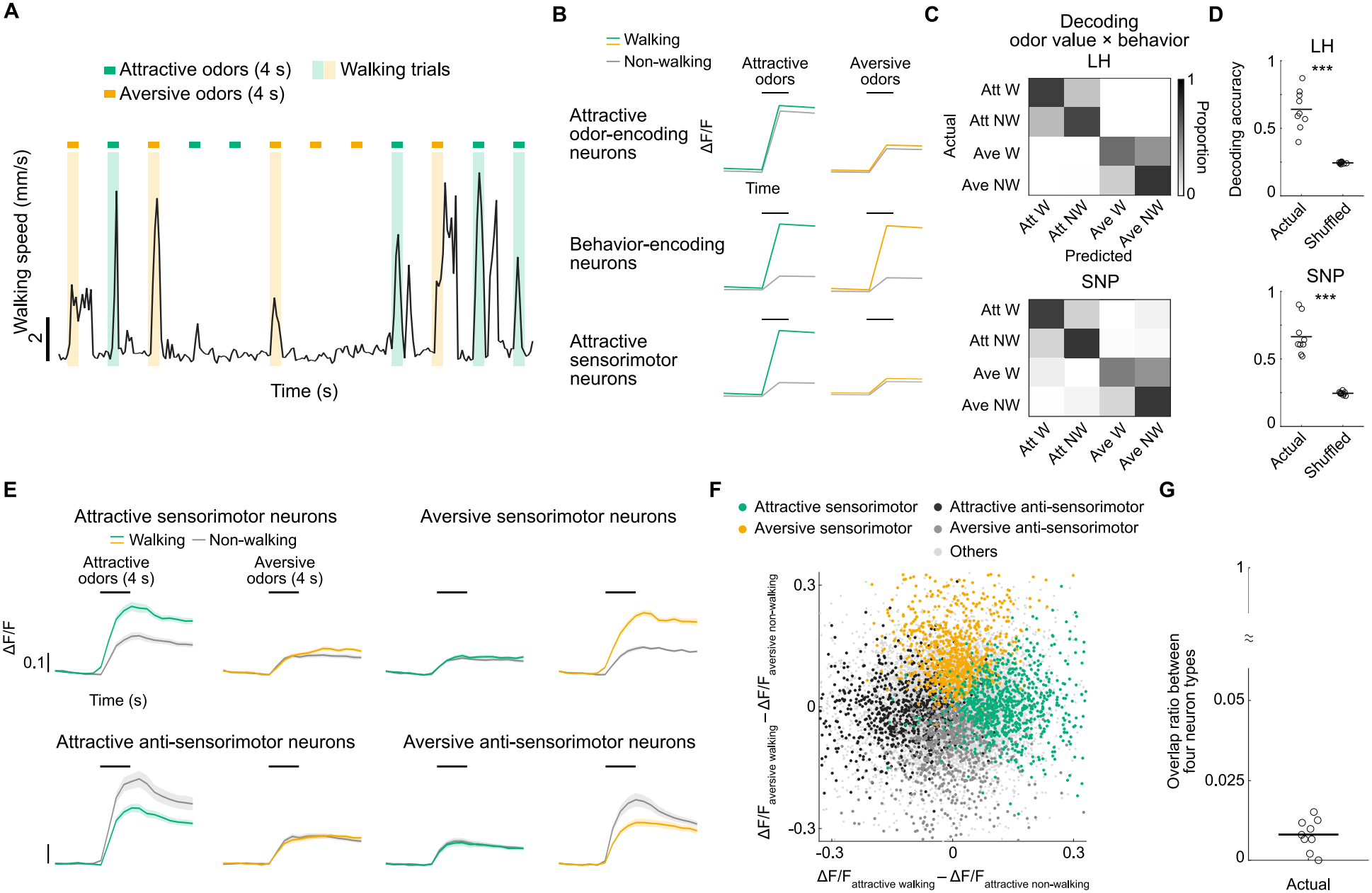
The LH and SNP house value-specific sensorimotor and anti-sensorimotor neurons. **A**, Walking speed of an example fly before, during, and after the application of attractive and aversive odors. Colored horizontal bars indicate odor application periods. Colored shades indicate walking trials. **B**, Schematics of hypothetical neural activity of attractive odor-encoding (top), behavior-encoding (middle), and attractive sensorimotor neurons (bottom). Colored and gray traces indicate the activity in walking and non-walking trials. **C**, Confusion matrix showing the proportion of trials in each entry. Decoders were trained to classify each trial into one of the four types using neural activity in the LH and SNP. Att W: attractive walking, Att NW: attractive non-walking, Ave W: aversive walking, Ave NW: aversive non-walking trials. **D**, Decoding accuracy using actual or shuffled data in the LH and SNP, evaluated by balanced accuracy (see Methods). Each circle represents a fly (*n* = 9). **E**, Trial- and neuron-averaged responses of four types of sensorimotor neurons to attractive and aversive odors. Solid lines and shaded regions represent mean and s.e.m. Neurons of each type are selected in each fly and then pooled across flies. *n* = 867 neurons for each sensorimotor neuron type. **F**, Relationship between the difference in odor responses between walking and non-walking trials (ΔF/F_walking_ − ΔF/F_non-walking_) for attractive (x-axis) and aversive (y-axis) odors. Neuron types are color-coded as follows: attractive sensorimotor (green), attractive anti-sensorimotor (black), aversive sensorimotor (orange), and aversive anti-sensorimotor (dark gray), and other neurons (light gray). Data across regions and flies are pooled. **G**, Overlap ratio (Jaccard index) between the four types of sensorimotor neurons (0.0080 ± 0.0016, mean ± s.e.m.; see Methods). Each circle represents a fly (*n* = 9). (D) Two-sided paired *t*-test; \*\*\**P* < 0.001 (LH, *P* = 3.8 × 10^−5^; SNP, *P* = 2.2 × 10^−5^). The data are from the same 9 flies as in Figure 1.

Our strategy for identifying sensorimotor neurons was grounded on two premises. First, if value-specific sensorimotor neurons existed in the LH or SNP, the value of the applied odor (attractive/aversive) and the behavioral outcome for each trial (walking/non-walking) should be simultaneously decoded from population neural activity. Second, neurons with large weights in the decoding model should possess the characteristics of sensorimotor neurons. We therefore built four decoders, each trained to classify one of the four combinations of odor values and behavioral outcomes. The prediction accuracy was significantly higher than that of controls where the odor-trial combinations were shuffled in both the LH and SNP (Figure 2C,D, Supplementary Figure 5A). Because the feedforward connection from the LH to the SNP is 2.6 times stronger than the feedback connection in the connectome^38^, these results suggest that sensorimotor transformation already takes place in the LH, rather than reflecting feedback from the SNP. Notably, neurons with the largest weights (top 5%) in decoders trained to classify attractive or aversive walking trials indeed exhibited the predicted characteristics of attractive and aversive sensorimotor neurons (Figure 2E, top, Supplementary Figure 5B). Furthermore, examinations of highly weighted neurons (top 5%) in decoders trained to classify attractive or aversive non-walking trials identified two other types of sensorimotor neurons exhibiting mirror symmetric responses relative to sensorimotor neurons: they are tuned to specific odor value and respond more strongly in non-walking rather than in walking trials (Figure 2E, bottom, Supplementary Figure 5B). Accordingly, we termed these “anti-sensorimotor neurons”.

To examine whether these four types of sensorimotor neurons are distinct entities, we plotted them in a 2D space defined by the differences in neural responses between walking and non-walking trials for attractive (x-axis) and aversive odors (y-axis, Figure 2F). The four neuron types formed non-overlapping clusters indicating that they perform distinct computations (Figure 2F,G). The correlation between activity of sensorimotor neurons and spontaneous behavior was weak (mean *r* = 0.04–0.13 for forward and turning speed; Supplementary Figure 2E), suggesting that these neurons specifically modulate odor-evoked behavior. Together, these results show that the LH and SNP house four types of odor value-specific sensorimotor and anti-sensorimotor neurons tied with behavioral execution and suppression.

### State neurons shape subsequent odor-evoked behavior

What then is the origin of behavioral outcome-dependent responses of sensorimotor neurons? One possibility is differences in ongoing neural activity, which has been shown to predict^39–42^ and affect^43–45^ subsequent sensory-evoked neural activity and behavior in other systems. If this were the case, pre-odor activity of LH/SNP neurons should contain sufficient information about the outcome (walking/non-walking) of subsequent odor-evoked behavior. To test this, we trained a decoder to predict the subsequent odor-evoked behavior from pre-odor neural activity of LH and SNP populations. We found that decoding accuracy was significantly higher than control in the LH and SNP for attractive odor trials (Figure 3A, Supplementary Figure 5C).

**Figure 3.**
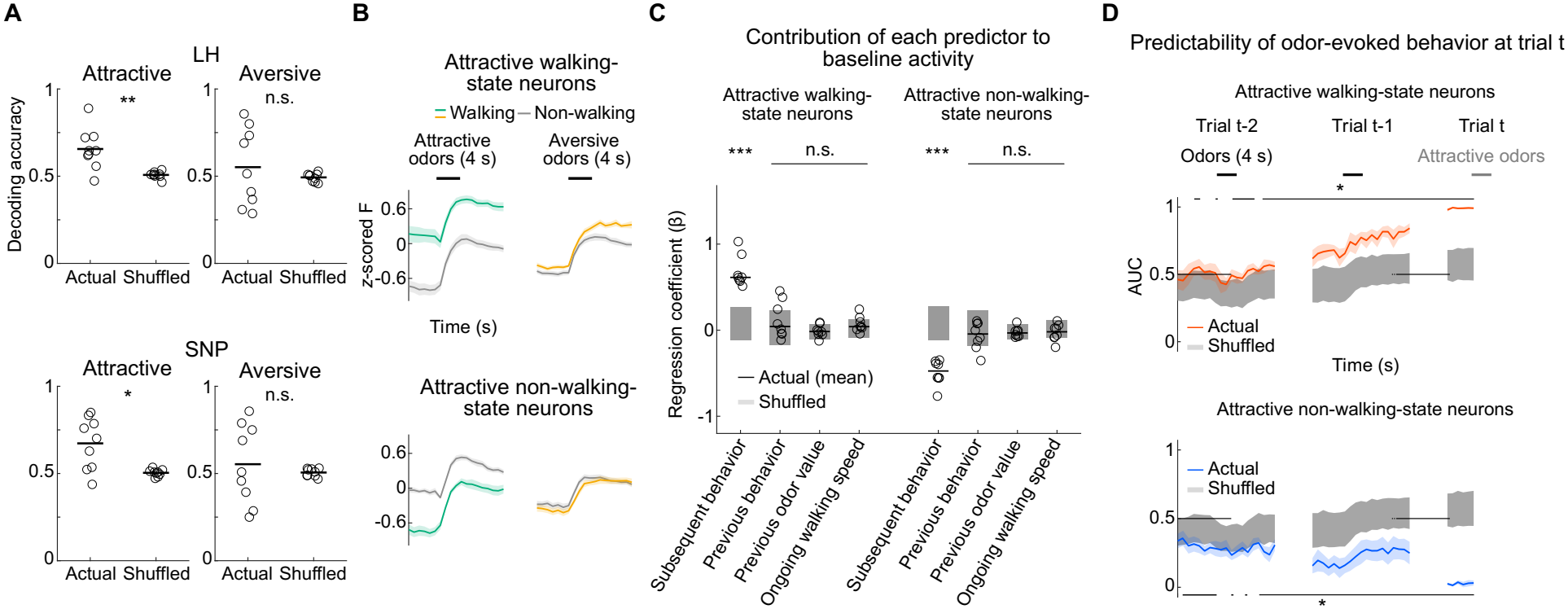
State neurons shape subsequent odor-evoked behavior. **A**, Accuracy of decoding behavioral output from pre-odor neural activity in attractive and aversive odor trials in the LH and SNP. Each circle represents a fly (*n* = 9). **B**, Population average responses of two types of state neurons to attractive and aversive odors. Neurons of each type are selected in each fly and then pooled across flies. *n* = 867 neurons for each state neuron type. **C**, Contribution of each predictor to baseline activity of attractive walking- and non-walking-state neurons in attractive odor trials. Contribution corresponds to the regression coefficient of each predictor (see Methods). Grey bands, 2.5–97.5th percentiles of the selection-matched null distribution (10,000 shuffles; see Methods). *n* = 8 flies (one fly was excluded because none of its walking trials met the criterion that baseline speed is below the threshold in both the current and the preceding trials). **D**, Frame-by-frame ROC analysis using the population-averaged activity of each type, whose performance was quantified with AUC. The AUC was computed for each fly from its own trials and then averaged across flies; colored lines and shading, mean ± s.e.m. across flies. Trial *t* indicates the attractive odor trial, while trials *t*-1 and *t*-2 represent the neutral or aversive odor trials. Grey bands, 2.5–97.5th percentile of the selection-matched null distribution (10,000 shuffles; see Methods). *n* = 9 (trial *t*), 7 (trial *t*−1) and 8 (trial *t*−2) flies. Because trials *t*−1 and *t*−2 were restricted to neutral or aversive odors, fewer trials were available at these lags; flies with fewer than two walking or two non-walking trials on trial *t* were excluded (see Methods). (A) Two-sided paired *t*-test with Holm correction across attractive and aversive odor trials: \**P* < 0.05, \*\**P* < 0.01 (Holm-adjusted; LH, attractive, *P* = 0.0081; SNP, attractive, *P* = 0.018; LH, aversive, *P* = 0.47; SNP, aversive, *P* = 0.56). (C) Two-sided empirical *P* value against the selection-matched null: \*\*\**P* < 0.001 (subsequent behavior; *P* = 2.0 × 10^−4^ for both walking- and non-walking-state neurons); n.s., not significant (*P ≥ 0.47*). (D) Two-sided empirical *P* value with Benjamini–Hochberg FDR correction across frames: \**q* < 0.05 (trial *t*−1, *q* ≤ 1.5 × 10^−3^ at all 19 frames for both neuron types; trial *t*−2, *q* < 0.05 at 11 of 19 frames for walking-state neurons (frames 4, 5, 8, 11–15 and 17–19) and at 12 of 19 frames for non-walking-state neurons (frames 3–8, 11, 14 and 16–19)). The data are from the same 9 flies as in Figure 1.

To identify individual neurons highly contributing to decoding, we analyzed neurons with the largest positive or negative weights (top and bottom 5%) in the decoder predicting the subsequent behavioral outcome from pre-odor neural activity in the LH and SNP. Analogous to the two attractive odor-specific sensorimotor neuron types, we identified corresponding value-specific neurons, termed attractive “walking-state” and “non-walking-state” neurons, whose activity was selectively elevated during the pre-odor period in attractive walking and non-walking trials, respectively (Figure 3B, Supplementary Figure 5D,E). To investigate the factors that modulate baseline activity of these neurons, we predicted the pre-odor activity in attractive odor trials using a linear model with four predictors: the previous odor-evoked behavior, the subsequent odor-evoked behavior, the previous odor value and the ongoing walking speed (see Methods). We found that only the subsequent behavior contributed significantly, with opposite signs for walking- and non-walking-state neurons (Figure 3C). These results suggest that an internal state is reflected in pre-odor neural dynamics and influences the behavioral outcome to attractive odors.

To ask how far in advance attractive walking- and non-walking-state neurons carry information about attractive odor-evoked behavior, we performed a frame-by-frame receiver operating characteristic (ROC) analysis, using the population-averaged activity of each group, and quantified performance as the area under the curve (AUC). We found that information about attractive odor-evoked behavior was already present at least two trials earlier (Figure 3D). Given the ∼1-min trial interval, these results indicate that behaviorally predictive internal states persist over a time scale of minutes.

### Sensorimotor and state neurons causally affect behavior

We aimed to identify the specific cell types of sensorimotor and state neurons by screening 27 genetic driver lines labelling neurons that receive inputs in the SNP. For each line, we recorded odor-evoked responses to three attractive and three aversive odors, computed the AUC to quantify how well that activity discriminated walking from non-walking trials, and identified several candidates of sensorimotor and state neurons exhibiting the response properties characterized in pan-LH/SNP recording (Figure 4A,B, Supplementary Figures 2F and 6A–C).

**Figure 4.**
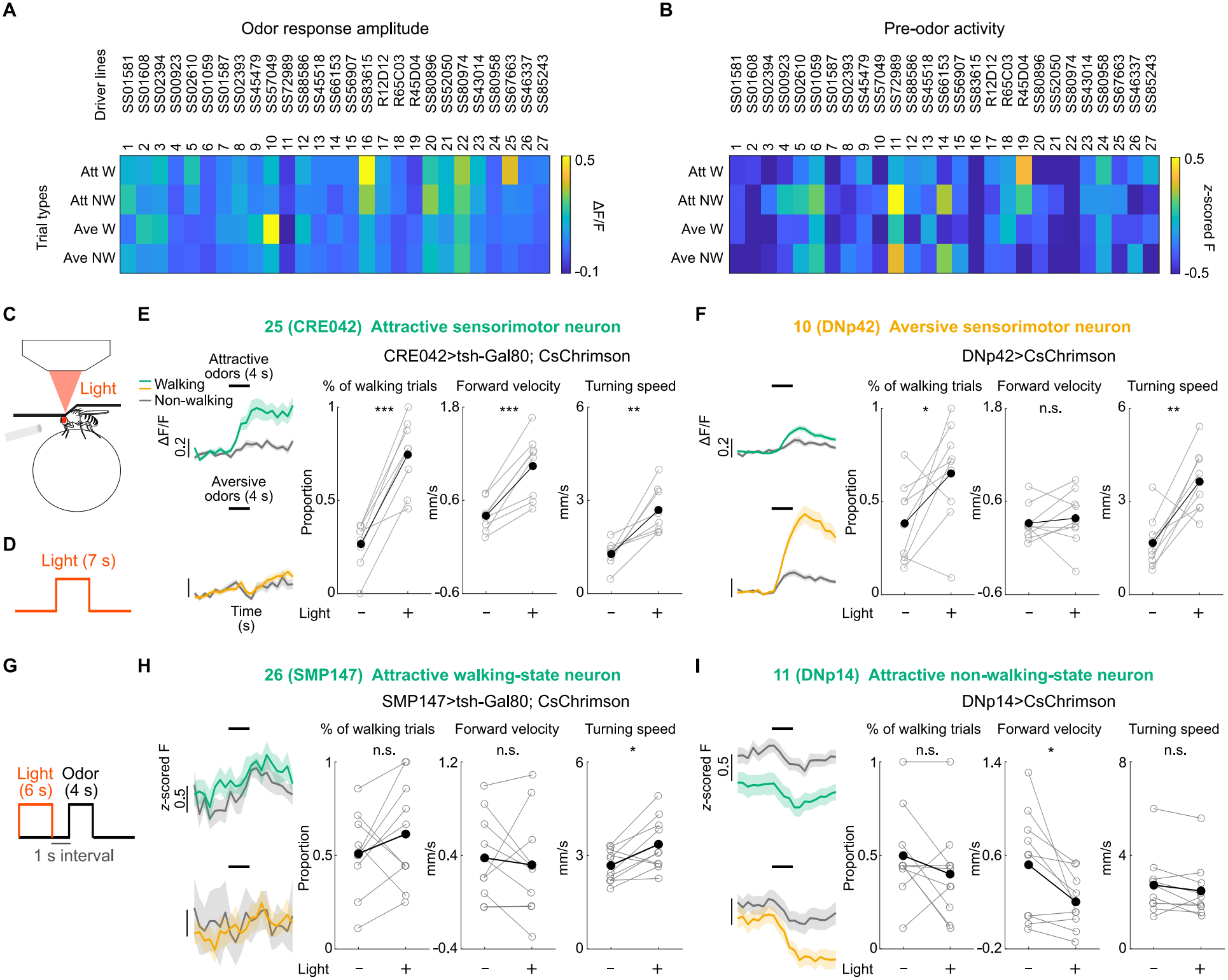
Sensorimotor and state neurons causally affect behavior. **A,B**, Average odor response (ΔF/F) (A) and pre-odor activity (*z*-scored F) (B) of neurons labeled by the 27 screened driver lines in different trial types (Att W, Att NW, Ave W, Ave NW). *n* = 2–5 flies. **C,D**, Schematics illustrating the experimental setup (C) and the time course (D) of optogenetic stimulation. **E,F**, Left: average neural activity (ΔF/F) in each of the four trial types for CRE042 (E) and DNp42 (F) lines. Solid lines and shaded regions represent mean and s.e.m. Right: percentage of walking trials, forward velocity, and turning speed in light-off and light-on trials. Gray lines indicate data from individual flies and black lines indicate an average across flies. *n* = 8–10 flies. **G**, Schematics illustrating the time course of optogenetic stimulation and odor application. **H,I**, Left: average neural activity (*z*-scored F) in each of the four trial types for SMP147 (H) and DNp14 (I) lines. Solid lines and shaded regions represent mean and s.e.m. Right: percentage of walking trials, forward velocity, and turning speed in light-off and light-on trials. Gray lines indicate data from individual flies and black line indicates an average across flies. *n* = 8–10 flies. One-tailed paired t-test with Holm correction: \**P* < 0.05, \*\**P* < 0.01, \*\*\**P* < 0.001. See Supplementary Table 3 for exact statistics.

With specific driver lines at hand, we performed optogenetic experiments to probe the causal roles of respective neuron types. Because our lines mainly label only a single neuron type, we opted to activate, rather than silence, these neurons using CsChrimson to avoid functional compensation by other neurons (Figure 4C,D). Activation of representative attractive sensorimotor neurons (CRE042) significantly increased the percentage of walking trials and forward velocity with a moderate increase in turning speed (Figure 4E), which closely resemble odor-evoked attraction behaviors characterized in separate experiments (Supplementary Figure 2B,C). In contrast, activation of representative aversive sensorimotor neurons (DNp42^46^) significantly increased the percentage of walking trials and turning speed without altering forward velocity (Figure 4F), resembling aversion behaviors (Supplementary Figure 2B,C).

Genetic controls showed no such behavioral changes (Supplementary Figure 6D). These results demonstrate that specific attractive and aversive sensorimotor neurons are each sufficient to drive their corresponding behaviors.

We next examined whether activation of anti-sensorimotor neurons suppresses odor-evoked behavior by pairing odor application with concurrent optogenetic stimulation (Supplementary Figure 6E). While optogenetic stimulation of one candidate aversive anti-sensorimotor neuron type (known as DNp30) failed to show significant change in odor-evoked behavior (Supplementary Figure 6F), another candidate type (known as MBON31) significantly suppressed forward velocity specifically during aversive odor trials (Supplementary Figure 6G), an effect absent in genetic controls (Supplementary Figure 6H). These results indicate that specific anti-sensorimotor neurons are sufficient to suppress behavior.

We then evaluated state neurons, hypothesizing that their pre-odor activation would alter subsequent odor-evoked behavior without driving immediate behavior, unlike sensorimotor neurons. To test this, we optogenetically stimulated the state neurons for 6 s ending 1 s before odor onset, a gap sufficient for CsChrimson-evoked activity to return to baseline^47^ (Figure 4G). Stimulation of representative attractive walking-state neurons (SMP147) altered subsequent odor-evoked behavior specifically in attractive odor trials; it increased the turning speed without increasing the forward velocity (Figure 4H, Supplementary Figure 6I). This suggests that different types of state neurons may prime different aspects of walking behavior. Conversely, stimulation of representative attractive non-walking-state neurons (DNp14) decreased forward velocity specifically during attractive odor trials consistent with the expected function of this cell type (Figure 4I, Supplementary Figure 6J). Notably, optogenetic stimulation did not induce immediate behavior during the pre-odor period, making state neurons functionally distinct from sensorimotor neurons (Supplementary Figure 6I,J). We did not observe significant behavioral changes following stimulation in another candidate of state neuron (known as SMP148) and genetic controls (Supplementary Figure 6K,L).

Together, these results identify a highly coordinated neuronal ensemble for odor value-specific sensorimotor transformation: sensorimotor and anti-sensorimotor neurons directly execute or suppress behavioral outputs constituting an antagonistic system for flexible behavioral control, while state neurons set the internal state that modulates specific aspects of future actions.

### A connectome-guided circuit model recapitulates sensorimotor computation

We finally examined how sensorimotor and state neurons could interact within a circuit to express their dynamics by developing a minimal circuit model incorporating the connectome data^38,48^. Among possible mechanisms that can generate differential responses of sensorimotor neurons, we focused on a flip-flop motif comprising mutual inhibition, which is one of the simplest circuit motifs producing dichotomic outputs. Connectome analysis and simulation confirmed this choice, because the specific sensorimotor neuron types we identified were connected to a substantial number of flip-flop motifs in one or two synaptic hops (Figure 5A–C; Supplementary Figures 7A and 8). We incorporated state neurons into this model as modulatory inputs that switch the state of the flip-flop, allowing one inhibitory pool of neurons to win over the other and gate the output of sensorimotor neurons (Figure 5D). This is also supported by the connectome data showing that the specific state neurons we identified are connected to flip-flop motifs within two synaptic hops (Figure 5E; Supplementary Figure 7B), with some motifs also connected to sensorimotor neurons (Supplementary Figure 7C,D). Because sensorimotor neurons respond to odors with specific value, the last required component of a minimal circuit is the value-selective olfactory input to these neurons (Figure 5F). To determine whether feedforward olfactory wiring accounts for the value selectivity of sensorimotor neurons, we calculated the effective di-synaptic input they receive from each antennal lobe projection neuron, whose odor responses are characterized previously^17^ (see Methods). Indeed, we found that the simulated attractive and aversive sensorimotor neurons responded more strongly to attractive and aversive odors, respectively, suggesting that the value tuning originates in the wiring between the antennal lobe projection neurons and sensorimotor neurons (Figure 5G).

**Figure 5.**
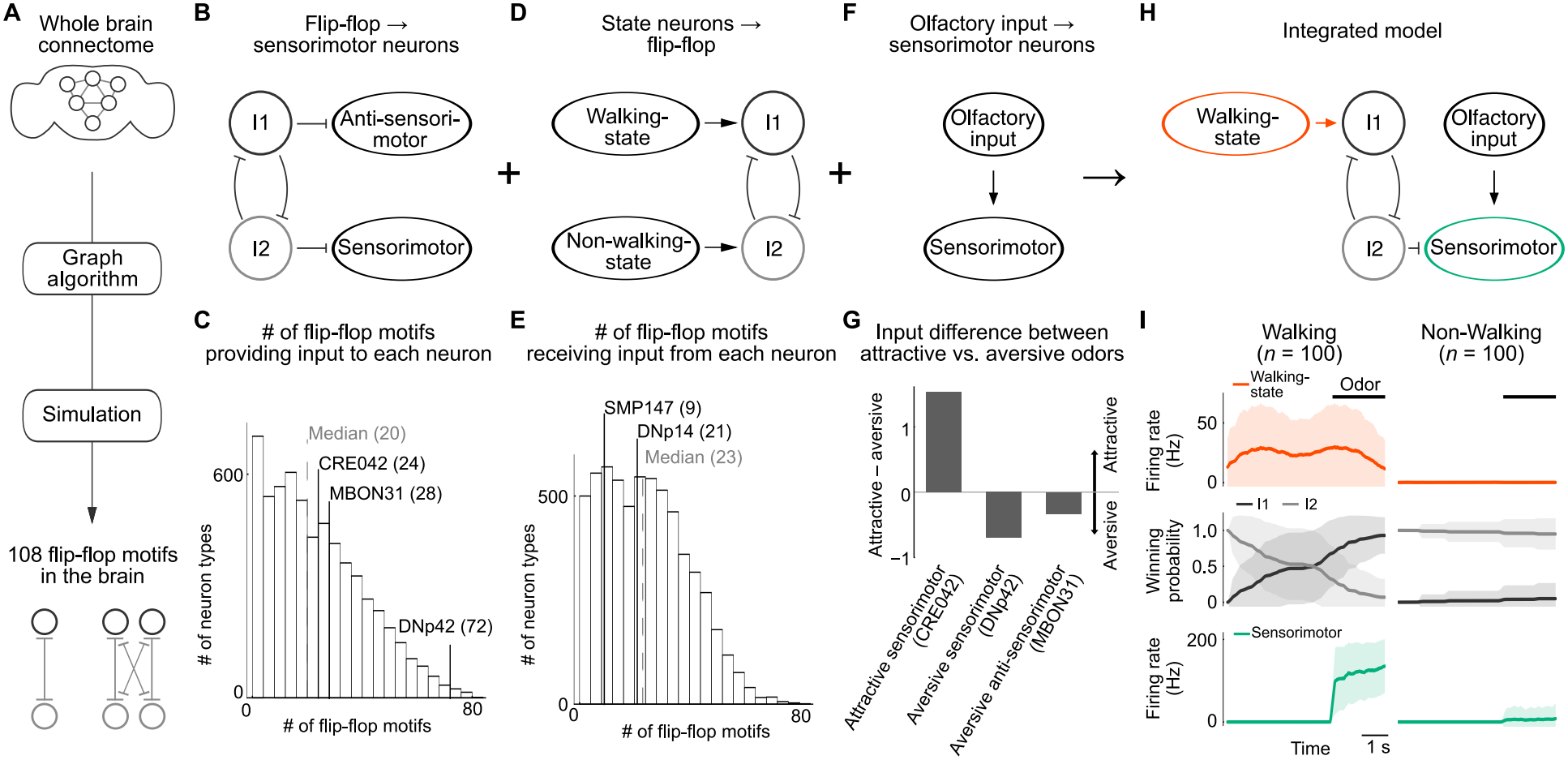
A connectome-guided circuit model recapitulates sensorimotor computation. **A**, Schematics explaining the workflow to identify flip-flop motifs from the whole brain connectome dataset. **B,D,F,H**, Schematics depicting the circuit components quantified or simulated in the adjacent panels. I1 and I2 denote the two mutually inhibitory neuronal pools of the flip-flop, and “Sensorimotor” and “State” denote sensorimotor and state neurons, respectively. **C,E**, Distributions of the number of flip-flop motifs that provide direct or di-synaptic input to (C), or receive direct or di-synaptic input from (E), each neuron type in the connectome (see Methods). Black lines mark the sensorimotor (CRE042 and DNp42) and anti-sensorimotor (MBON31) neurons (C) and the state neurons (SMP147 and DNp14) (E). Dashed lines mark the median across all neuron types. Numbers in parentheses indicate the number of flip-flop motifs for each neuron. **G**, Difference in effective input to each sensorimotor neuron type between attractive and aversive odors. The effective input corresponds to an odor response of each sensorimotor neuron simulated from that of projection neurons to 3 attractive and 3 aversive odors^17^. The bar plot shows the difference between average responses to 3 attractive and 3 aversive odors. Notably, the sign of this difference matches the expected tuning of each of the specific sensorimotor neurons. **I**, Dynamics of an integrated minimal spiking network model combining the three circuit components shown in (B,D,F). Simulated traces show the activity of state neurons (top), the winning probabilities of I1 and I2 flip-flop pools (middle), and the activity of sensorimotor neurons (bottom). In the walking condition, activation of the state neuron switches the flip-flop to the walking state, in which I1 becomes the winning pool, thereby relieving sensorimotor neurons of inhibition from I2 and permitting them to express an odor-evoked response (left). The state neurons were driven by a triangular ramp rising from 0 to 100 Hz over 2 s and falling back to zero over the following 2 s. The onset time of this ramp was sampled independently from a uniform distribution on each trial. In the non-walking condition, the state neuron remains silent, and the resulting activity of I2 suppresses the odor-evoked response of sensorimotor neurons (right). Traces show the mean ± s.d. across *n* = 100 trials per condition.

A conductance-based spiking network model combining these connectome-guided motifs reproduced our key experimental findings (Figure 5H,I). Activation of walking-state neurons switched the flip-flop (comprising mutually inhibitory neuronal pools I1 and I2) into an I1-winning walking state, relieving the sensorimotor neurons from I2 suppression, thus allowing them to respond robustly to odor inputs (Figure 5I and Supplementary Figure 7E). The output of our model does not depend on the precise dynamics of state neurons; as long as the state neurons are activated above threshold, they can switch the flip-flop that keeps the gate open for sensorimotor neurons. Conversely, activation of non-walking-state neurons switched the flip-flop into I2-winning non-walking state, preventing the sensorimotor neurons from responding to odors (Figure 5I and Supplementary Figure 7E). Thus, our connectome-guided circuit model offers a biologically plausible mechanism through which state neurons gate sensorimotor neurons to drive olfactory behavior.

## Discussion

Our results uncover the neural basis of flexible sensorimotor transformation in the *Drosophila* LH and SNP. The transformation is implemented by two functionally distinct neural populations – sensorimotor and state neurons – that collectively control odor value-dependent execution and suppression of action. Connectome and modeling analyses show how these cells can interact within a circuit to dynamically bridge sensory value, internal state, and motor execution.

We found that sensorimotor computation already takes place in the LH, placing this region as a site for action selection and execution rather than mere sensory processing. Sensorimotor neurons were divided into subgroups showing specificity to innately attractive or aversive odors. This segregated organization is suitable in connecting opposing odor values extracted in distinct LH subcircuits^30^ to appropriate behaviors without interference. We also identified value-specific anti-sensorimotor neurons that are strongly activated in trials where flies did not move in response to odors. Optogenetic activation of these neurons suppressed specific aspects of behavior, demonstrating that flies actively inhibit, rather than fail to elicit, odor-evoked behaviors through anti-sensorimotor neurons. The antagonistic architecture we observe, with sensorimotor neurons promoting and anti-sensorimotor neurons suppressing behavior, indicates that behavioral execution is not achieved by a single pathway whose activity crosses a threshold, but by the balance between opposing populations. Such opponent architecture recurs across circuits and species, including the direct and indirect striatal pathways exerting opposing effects on movement^49^, and the motor and prefrontal cortices controlling learned, sensory cue-based go no-go decisions^50,51^, raising the possibility that a push-pull logic is a general solution for converting environmental cues into regulated execution of behavior.

We also identified attractive odor-specific state neurons that bias future actions to attractive odors in the LH and SNP. State neurons are functionally different from sensorimotor neurons as their activation only alters the subsequent odor response with no effect on immediate behavior. This is a short-timescale form of internal state, distinct from the longer-timescale physiological and behavioral states (hunger, sleep pressure, arousal) known to shape *Drosophila* olfactory behavior^18–23^. Although ongoing neural activity has been shown to affect the following stimulus-driven behavior^43,45^, it remained unclear whether this activity broadly modulates behavior or selectively biases responses to certain stimuli. We found that attractive walking- and non-walking-state neurons modulate subsequent behavioral responses to attractive but not aversive odors, in support of the latter hypothesis. Furthermore, optogenetic manipulation of state neurons suggested that different sets of state neurons independently bias specific aspects of behavior such as forward walking and turning (Figure 4H,I), a mechanism suitable for flexible modulation of context-relevant actions. Although it remains to be investigated how state neurons themselves are modulated, candidates include dopaminergic pathways that have been indicated to motivate odor-evoked walking^52,53^ and neuropeptide systems that regulate internal states of hunger, aggression, and courtship^54,55^. The SNP receives extensive innervation from both dopaminergic and peptidergic neurons, making this possibility worth exploring^38,48,56–60^. A remaining question is the lack of aversive counterparts of state neurons. One possibility is that aversive states are encoded outside the regions we recorded from: internal states correlated with visual threat have been reported in brain regions ventral to the SNP^61^. A candidate region is the anterior ventrolateral protocerebrum (AVLP), another major third-order olfactory center^62^ that is implicated in the processing of aversive odors^46^.

While sensorimotor neurons exhibited largely similar responses in the LH, SLP, and SMP, one characteristic was unique to the SMP: a significantly steeper, positive signal-to-noise correlation slope. This indicates that sensorimotor neurons with similar tuning co-fluctuate more strongly in the SMP. Although a positive slope is in principle disadvantageous for information decoding^63^, it can also be beneficial for transmitting the excitation more reliably to downstream integrators and thus evoking robust behavior, as synchronous presynaptic activity has a stronger impact on a postsynaptic neuron than asynchronous activity^64,65^. Notably, this increase in slope is also observed at an earlier stage of the fly olfactory circuit; projection neurons in the same glomerulus pooling input from olfactory receptor neurons show higher signal and noise correlation than the cognate input neurons, and send highly overlapping axonal projections to the LH^66^, likely driving the integrating LH neurons more robustly. These results point to the active role of correlated fluctuations in both sensory and sensorimotor transformation as suggested in other systems^63,67^. Such reliable drive may be relayed to the fan-shaped body of the central complex through tangential neurons in the SNP^68^. Because the SNP receives extensive input from both LH and MB output neurons^62,69^, it may send integrated innate and learned odor information to the fan-shaped body for flexible olfactory navigation.

Finally, we examined how sensorimotor and state neurons could interact within a circuit to implement value-dependent behavioral gating. Connectome analysis revealed that they are connected via a flip-flop circuit motif comprising mutual inhibition between two pools of neurons (Figure 5A–E; Supplementary Figure 7A–D), and our simulation demonstrated that this circuit architecture is sufficient to reproduce functional characteristics of sensorimotor neurons (Figure 5H,I; Supplementary Figure 7E). Mutual inhibition is among the simplest circuit motifs capable of producing switch-like, bistable outputs from graded inputs^70^, making it suitable for a circuit that must convert a continuous value signal into a discrete decision to walk or not. We note that state and sensorimotor neurons themselves can be part of the inhibitory neuronal pools. A larger scale screening of cell types in the LH and SNP may identify such configuration in the connectome. Mutual inhibition, however, is not the only mechanism that can explain the sensorimotor computation. For instance, the simplest of all is the direct excitatory input from state to sensorimotor neurons although a separate mechanism for generating bistable activity of state neurons is required. Recurrent excitation is also a canonical circuit motif that can support self-sustaining, switch-like network states^71,72^ found, for example, in the *Drosophila* central complex^73–75^. Future studies should determine how these mechanisms interact to dynamically regulate internal states to shape odor-evoked behaviors.

## Methods

### Animals

Flies (*Drosophila melanogaster*) were raised on a standard cornmeal agar under a 12-h/12-h light/dark cycle at 25 °C. All experiments were performed on female flies 2–5 days after eclosion, except for recordings from specific neurons (Figure 4, Supplementary Figure 6) where female flies 7–14 days after eclosion were used to enhance the expression of GCaMP. Flies were starved for 4–6 h with water prior to experiments.

Fly stocks used in this study are *UAS-mCherry.NLS* (# 38425), *nSyb-Gal4.S* (# 51635), *UAS-GCaMP6s*(vk00005) (# 42749), *UAS-CsChrimson.mVenus*(attP2) (# 55136), *p65.AD.Uw*(attP40); *Gal4.DBD.Uw*(attP2) (empty split-Gal4, # 79603), *VT008142-p65.AD*(attP40); *VT046808-Gal4.DBD*(attP2) (SS01581, # 75904)^97^, *VT047755-p65.AD*(attP40); *R47D05-Gal4.DBD*(attP2) (SS01608, # 75954)^97^, *R61H01-p65.AD*(attP40); *R82C10-Gal4.DBD*(attP2) (SS02394, # 75961)^97^, *VT057470-p65.AD*(attP40); *VT033947-Gal4.DBD*(attP2) (SS00923, # 75977)^97^, *VT029814-p65.AD*(attP40); *VT008145-Gal4.DBD*(attP2) (SS02610, # 86759)^97^, *R21F01-p65.AD*(attP40); *R22D06-Gal4.DBD*(attP2) (SS01059, # 75834)^97^, *R11H10-p65.AD*(attP40); *VT033947-Gal4.DBD*(attP2) (SS01587, # 75917)^97^, *VT023490-p65.AD*(attP40); *R80H02-Gal4.DBD*(attP2) (SS02393, # 75933)^97^, *VT031392-p65.AD*(attP40); *VT045568-Gal4.DBD*(attP2) (SS45479, # 88392)^98^, *R32A04-p65.AD*(attP40); *VT008881-Gal4.DBD*(attP2) (SS57049, # 87218)^98^, *VT006204-p65.AD*(attP40); *VT002329-Gal4.DBD*(attP2) (SS72989, # 87563)^98^, *R21C04-p65.AD*(attP40); *R52F11-Gal4.DBD*(attP2) (SS88586, # 87311)^98^, *VT014708-p65.AD*(attP40); *R14G03-Gal4.DBD*(attP2) (SS45518, # 88399)^98^, *R24F02-p65.AD*(attP40); *VT024643-Gal4.DBD*(attP2) (SS66153, # 88657)^98^, *VT044519-p65.AD*(attP40); *VT040969-Gal4.DBD*(attP2) (SS56907, # 87048)^98^, *VT044959-p65.AD*(attP40); *R52F12-Gal4.DBD*(attP2) (SS83615, # 88383)^98^, *R12D12-Gal4*(attP2) (R12D12, # 48506)^99^, *R45D04-Gal4*(attP2) (R45D04, # 48160)^99^, *R65C03-Gal4*(attP2) (R65C03, # 41290)^99^, *R93D10-p65.AD*(vk00027), *VT006866-Gal4.DBD*(attP2) (SS80896, # 88662)^100^, *VT057286-p65.AD*(attP40); *VT008170-Gal4.DBD*(attP2) (SS52050, # 89438)^100^, *R93A02-p65.AD*(attP40); *R10B07-Gal4.DBD*(attP2) (SS80974, # 87902)^100^, *VT055812-p65.AD*(attP40); *VT029309-Gal4.DBD*(attP2) (SS43014, # 87591)^98^, *R76G09-p65.AD*(attP40); *R91D10-Gal4.DBD*(attP2) (SS80958, # 87907)^100^, *R47A08-p65.AD*(JK22C); *R71C11-Gal4.DBD*(attP2) (SS67663, # 88590)^100^, *VT037550-p65.AD*(attP40); *VT046831-Gal4.DBD*(attP2) (SS46337, # 88821)^98^, *R31C03-p65.AD*(attP40); *VT048879-Gal4.DBD*(attP2) (SS85243, # 88473)^98^ from Bloomington Drosophila Stock Center; *UAS-opGCaMP6s*(attP5) (a gift from G. Rubin); *UAS-mC3PA-GFP*(vk00005) (a gift from Y. Aso)^37^; *tsh-Gal80* (a gift from A. Moore).

Genotypes used in individual figures are as follows:

Figures 1–3 and Supplementary Figures 1–5:

*UAS-opGCaMP6s*(attP5), *UAS-mCherry.NLS*; *UAS-mC3PA-GFP*(vk00005), *nSyb-Gal4.S*

Figure 4A,B; Supplementary Figure 6A–C; and neural activity traces in Figure 4E,F,H,I and Supplementary Figure 6G:

1: *VT008142-p65.AD*(attP40)/*UAS-opGCaMP6s*(attP5); *VT046808-Gal4.DBD*(attP2)/*UAS-GCaMP6s*(vk00005)

2: *VT047755-p65.AD*(attP40)/*UAS-opGCaMP6s*(attP5); *R47D05-Gal4.DBD*(attP2)/*UAS-GCaMP6s*(vk00005)

3: *R61H01-p65.AD*(attP40)/*UAS-opGCaMP6s*(attP5); *R82C10-Gal4.DBD*(attP2)/*UAS-GCaMP6s*(vk00005)

4: *VT057470-p65.AD*(attP40)/*UAS-opGCaMP6s*(attP5); *VT033947-Gal4.DBD*(attP2)/*UAS-GCaMP6s*(vk00005)

5: *VT029814-p65.AD*(attP40)/*UAS-opGCaMP6s*(attP5); *VT008145-Gal4.DBD*(attP2)/*UAS-GCaMP6s*(vk00005)

6: *R21F01-p65.AD*(attP40)/*UAS-opGCaMP6s*(attP5); *R22D06-Gal4.DBD*(attP2)/*UAS-GCaMP6s*(vk00005)

7: *R11H10-p65.AD*(attP40)/*UAS-opGCaMP6s*(attP5); *VT033947-Gal4.DBD*(attP2)/*UAS-GCaMP6s*(vk00005)

8: *VT023490-p65.AD*(attP40)/*UAS-opGCaMP6s*(attP5); *R80H02-Gal4.DBD*(attP2)/*UAS-GCaMP6s*(vk00005)

9: *VT031392-p65.AD*(attP40)/*UAS-opGCaMP6s*(attP5); *VT045568-Gal4.DBD*(attP2)/*UAS-GCaMP6s*(vk00005)

10: *R32A04-p65.AD*(attP40)/*UAS-opGCaMP6s*(attP5); *VT008881-Gal4.DBD*(attP2)/*UAS-GCaMP6s*(vk00005)

11: *VT006204-p65.AD*(attP40)/*UAS-opGCaMP6s*(attP5); *VT002329-Gal4.DBD*(attP2)/*UAS-GCaMP6s*(vk00005)

12: *R21C04-p65.AD*(attP40)/*UAS-opGCaMP6s*(attP5); *R52F11-Gal4.DBD*(attP2)/*UAS-GCaMP6s*(vk00005)

13: *VT014708-p65.AD*(attP40)/*UAS-opGCaMP6s*(attP5); *R14G03-Gal4.DBD*(attP2)/*UAS-GCaMP6s*(vk00005)

14: *R24F02-p65.AD*(attP40)/*UAS-opGCaMP6s*(attP5); *VT024643-Gal4.DBD*(attP2)/*UAS-GCaMP6s*(vk00005)

15: *VT044519-p65.AD*(attP40)/*UAS-opGCaMP6s*(attP5); *VT040969-Gal4.DBD*(attP2)/*UAS-GCaMP6s*(vk00005)

16: *VT044959-p65.AD*(attP40)/*UAS-opGCaMP6s*(attP5); *R52F12-Gal4.DBD*(attP2)/*UAS-GCaMP6s*(vk00005)

17: *UAS-opGCaMP6s*(attP5)/+; *R12D12-Gal4*(attP2)/*UAS-GCaMP6s*(vk00005)

18: *UAS-opGCaMP6s*(attP5)/+; *R45D04-Gal4*(attP2)/*UAS-GCaMP6s*(vk00005)

19: *UAS-opGCaMP6s*(attP5)/+; *R65C03-Gal4*(attP2)/*UAS-GCaMP6s*(vk00005)

20: *UAS-opGCaMP6s*(attP5)/+; *R93D10-p65.AD*(vk00027), *VT006866-Gal4.DBD*(attP2)/*UAS-GCaMP6s*(vk00005)

21: *VT057286-p65.AD*(attP40)/*UAS-opGCaMP6s*(attP5); *VT008170-Gal4.DBD*(attP2)/*UAS-GCaMP6s*(vk00005)

22: *R93A02-p65.AD*(attP40)/*UAS-opGCaMP6s*(attP5); *R10B07-Gal4.DBD*(attP2)/*UAS-GCaMP6s*(vk00005)

23: *VT055812-p65.AD*(attP40)/*UAS-opGCaMP6s*(attP5); *VT029309-Gal4.DBD*(attP2)/*UAS-GCaMP6s*(vk00005)

24: *R76G09-p65.AD*(attP40)/*UAS-opGCaMP6s*(attP5); *R91D10-Gal4.DBD*(attP2)/*UAS-GCaMP6s*(vk00005)

25: *R47A08-p65.AD*(JK22C)/*UAS-opGCaMP6s*(attP5); *R71C11-Gal4.DBD*(attP2)/*UAS-GCaMP6s*(vk00005)

26: *VT037550-p65.AD*(attP40)/*UAS-opGCaMP6s*(attP5); *VT046831-Gal4.DBD*(attP2)/*UAS-GCaMP6s*(vk00005)

27: *R31C03-p65.AD*(attP40)/*UAS-opGCaMP6s*(attP5); *VT048879-Gal4.DBD*(attP2)/*UAS-GCaMP6s*(vk00005)

Figure 4E:

25: *R47A08-p65.AD*(JK22C)/*tsh-Gal80*; *R71C11-Gal4.DBD*(attP2)/*UAS-CsChrimson.mVenus*(attP2)

Figure 4F:

10: *R32A04-p65.AD*(attP40)/+; *VT008881-Gal4.DBD*(attP2)/*UAS-CsChrimson.mVenus*(attP2)

Figure 4H and Supplementary Figure 6I:

26: *VT037550-p65.AD*(attP40)/*tsh-Gal80*; *VT046831-Gal4.DBD*(attP2)/*UAS-CsChrimson.mVenus*(attP2)

Figure 4I and Supplementary Figure 6J:

11: *VT006204-p65.AD*(attP40)/+; *VT002329-Gal4.DBD*(attP2)/*UAS-CsChrimson.mVenus*(attP2)

Supplementary Figure 6D,H,L:

*p65.AD.Uw*(attP40)/+; *Gal4.DBD.Uw*(attP2)/*UAS-CsChrimson.mVenus*(attP2)

Supplementary Figure 6F:

1: *VT008142-p65.AD*(attP40)/+; *VT046808-Gal4.DBD*(attP2)/*UAS-CsChrimson.mVenus*(attP2)

Supplementary Figure 6G:

20: *tsh-Gal80*/+; *R93D10-p65.AD*(vk00027), *VT006866-Gal4.DBD*(attP2)/*UAS-CsChrimson.mVenus*(attP2)

Supplementary Figure 6K:

27: *R31C03-p65.AD*(attP40)/*tsh-Gal80*; *VT048879-Gal4.DBD*(attP2)/*UAS-CsChrimson.mVenus*(attP2)

### Olfactory stimulation

Odors were delivered with a custom-made, multi-channel olfactometer controlled by custom MATLAB (MathWorks) code or LabVIEW (National Instruments) through a data acquisition interface (NI cDAQ-9178, NI 9264, National Instruments) as previously described^17^. Briefly, an air stream (250 ml/min) was passed through 4 ml of odor solution diluted with mineral oil (nacalai tesque, 23334-85) or water except for apple cider vinegar, which was undiluted. The odorized air was further diluted by mixing it with a main air stream (1550 ml/min), a small portion of which was delivered frontally to the fly through a 2 mm diameter outlet placed 10 mm away from the fly. The speed of odorized air flow at the position of the fly was 0.3 m/s. During Ca^2+^ imaging, each odor was applied for 4 s with 60 s inter-trial interval in a block. The order of odor application was randomized in each block. For recordings from LH, SLP, and SMP neurons, experiments consisted of 6 blocks using a total of 8 odors: 3 attractive, 2 neutral, and 3 aversive. The attractive odors were 2-pentanone (Wako, Cat# 133-03743, CAS: 107-87-9), 2-butanone (Sigma-Aldrich, Cat# 04380, CAS: 78-93-3), and apple cider vinegar (ACV; Mizkan). The neutral odors were ethyl acetate (Sigma-Aldrich, Cat#319902; CAS: 141-78-6) and water.

The aversive odors were 3-octanol (Tokyo chemical industry, Cat#O0121; CAS: 589-98-0), acetophenone (Sigma-Aldrich, Cat#A10701; CAS: 98-86-2), and 2-methylphenol (Sigma-Aldrich, Cat#C85700; CAS: 95-48-7). For recordings from specific neurons, experiments consisted of 6 blocks with 3 attractive and 3 aversive odors. For behavioral experiment, following additional odors were used: Propionic acid (Wako, Cat#163–04726 CAS: 79-09-4), Benzyl alcohol (Wako, Cat#027–01276; CAS: 100-51-6), Ethyl butyrate (Sigma-Aldrich Cat#E15701; CAS: 105-54-4), γ-butyrolactone (Sigma-Aldrich, Cat#B103608; CAS: 96-48-0), 3-methylthio-1-propanol (Sigma-Aldrich, Cat#318396; CAS: 505-10-2), Hexanoic acid (Sigma-Aldrich, Cat#153745; CAS: 142-62-1), Mineral oil (nacalai tesque, Cat#23334-85; CAS: 64741-97-5), and air control.

### Fly preparation

Flies for imaging experiments were prepared as described previously^17^. Briefly, individual flies were cold anesthetized on ice, placed in a holding device fixed to a Peltier plate held at 4 °C, and attached to a custom-made imaging plate with ultraviolet-curing adhesive (NOA 68, Norland) such that the dorsal part of the fly head was accessible through a small hole in the middle of the plate. After covering the head with saline containing 103 mM NaCl, 3 mM KCl, 5 mM N-tris (hydroxymethyl) methyl-2-aminoethane-sulfonic acid, 8 mM trehalose, 10 mM glucose, 26 mM NaHCO_3_, 1 mM NaH_2_PO_4_, 1.5 mM CaCl_2_, and 4 mM MgCl_2_ (osmolarity adjusted to 270-275 mOsm), a small portion of the cuticle was removed to expose the brain. Fat bodies and tracheae above the recording region were gently removed. Saline was bubbled with 95% O_2_/5% CO_2_ and perfused at a rate of 1 ml/min during the recording.

### Behavioral recording and in vivo two-photon Ca^2+^ imaging

Flies were placed on a custom-made 8-mm diameter ball which was shaped from LAST-A-FOAM FR-7120 (General Plastics), floating in a custom-built ball holder (Electronics workshop, Zoological Institute, University of Cologne). The airflow supporting the ball was adjusted to the minimal level that would spin the ball when the fly stepped on it. The ball and the fly were lit by an infrared light (730 nm, M730L4, Thorlabs). The ball was painted with a black, oil-based pen (Name Pen, Sakura Color Products Corporation). A camera (Firefly, FMVU-03MTM-CS, FLIR) with a 730 nm bandpass filter covering the lens (FL730-10, Thorlabs) provided a sideview of the fly on the ball, and was used to collect videos at 30 fps with Fictrac software^76^. Prior to each experiment, the fly’s position was adjusted until it could smoothly walk on the ball. Ca^2+^ imaging was conducted using a two-photon Bergamo II microscope (Thorlabs), which was equipped with a piezo motor (PFM450E, Thorlabs) that drives a water immersion objective lens (W Plan-Apochromat, 20×, numerical aperture 1.0, Zeiss) along the z axis. GCaMP was excited with a Ti:Sapphire laser (MaiTai eHP DeepSee, Spectra-Physics) mode-locked at 980 nm.

GCaMP signals were collected with an external GaAsP detector through 525-550 nm bandpass + 562 long-pass filter. Functional images were acquired by scanning a 388 × 226 × 114 μm volume with 1.01 × 1.01 μm pixel size and 1.90 μm slice interval. The scanning rate was about 0.98 s/volume in these experiments. For population imaging experiments, the Ca^2+^ imaging protocol consisted of two phases: an initial 10-min continuous recording phase without odor stimuli, followed by a stimulation phase comprising 6 blocks of 8 odors. After Ca^2+^ imaging, a Ti:Sapphire laser was mode-locked at 1015 nm and the volume was scanned with 0.298 × 0.298 μm pixel size and 1.00 μm slice interval to acquire nuclear-localized mCherry and GFP-derived signals (reflecting mainly GCaMP signals and partly pre-activated PA-GFP signals) at high resolution through a 525-550 nm and a 607-670 nm bandpass + 562 long-pass filter. For high resolution image, each volume was scanned 12 times and averaged to improve the signal-to-noise ratio and reduce motion artifacts. For imaging of specific driver lines, the protocol consisted solely of the odor stimulation phase.

### PA-GFP photoactivation

For PA-GFP photoactivation following Ca^2+^ imaging, 1 μM tetrodotoxin (TTX, cat# 32775-51, nacalai tesque) was bath-applied to reduce the baseline fluorescence of GCaMP. 20 min after TTX application, mCherry and GFP-derived signals (reflecting reduced GCaMP signals and pre-activated PA-GFP signals) were acquired at high spatial resolution (spatial resolution of the image was 0.298 × 0. 298 μm pixel size and 1.0 μm slice interval: Figure 1F top, Supplementary Figure 1B left). Each volume was scanned 12 times and averaged to improve the signal-to-noise ratio and reduce motion artifacts. PA-GFP in the LH, SLP, or SMP neuropil was then photoactivated with 780 nm laser (20-25 mW) by scanning three-dimensional volumes of interest (VOIs). The VOI for the LH measured 42 μm in height, 44 μm in width, and 40 μm in depth, which roughly corresponds to the volume occupied by PN axonal terminals in the LH^30^ (Figure 1F middle, Supplementary Figure 1B middle). According to a previous study^32^, the SMP is located medial to the vertical lobe and dorsal to the horizontal lobe of the mushroom body, whereas the SLP is located lateral to the vertical lobe and dorsal to the horizontal lobe. Based on these anatomical features, the VOIs for the SLP and SMP were set using the vertical and horizontal lobes as landmarks. The VOI for the SLP measured 46 μm in height, 61 μm in width, and 20 μm in depth (Supplementary Figure 1B right), whereas the VOI for the SMP measured 61 μm in height, 62 μm in width, and 20 μm in depth (Figure 1F bottom). Each VOI was scanned 5 times in a single block with 0.122 × 0.122 μm pixel size and 1 μm slice interval. To cope with the slow drift of the brain, the position of the VOI was adjusted every block. Photoactivation phase consisted of four blocks. The LH was photostimulated in the first two and either the SLP or the SMP was photostimulated in the subsequent two blocks. 15 min after the photostimulation of the LH, SLP, or SMP, mCherry and GFP-derived signals (mainly reflecting photoactivated PA-GFP signals) were acquired (Figure 1F middle and bottom, Supplementary Figure 1B middle and right). In about half of the experiments, either in the later phase of Ca^2+^ imaging or during PA-GFP photoactivation, the position of part of the cell bodies slowly drifted to the extent that it was not possible to register to the template image as described later. In these cases, experiments were abandoned without analyzing any of the odor responses.

### Data analysis

Image processing and data analyses were conducted using custom code written in MATLAB (R2024b and R2025a, MathWorks), ThorimageLS (version 4.3, Thorlabs), ZEN (blue) (version 3.10.103.03000, Zeiss), Suite2p (version 0.14.4, running on Python 3.9.19)^77^, Advanced Normalization Tools (ANTs, version 2.6.3; command-line tools run on Ubuntu 24.04)^78^, and Cellpose (version 3.0.6, running on Python 3.12.12)^79^. Connectome analyses and network simulations were performed using custom code written in Python. The motif screen was run on Python 3.12.13 on an Amazon EC2 instance (m8i.96xlarge, Ubuntu 26.04 LTS), and all other computations were run on Python 3.12.11 on macOS Sonoma 14.1.2. Large language models were used to develop part of the code and for language editing.

### Motion correction through registration of images

Brain motion in Ca^2+^ imaging data was corrected through rigid followed by non-rigid registration based on GCaMP signals. Each XY planar image at each time frame was registered with sub-pixel precision to the mean baseline image of a trial that was least deviated from the others, by translating the image along X, Y, and Z axes to maximize the cross correlation. Each XY planar image was then divided into subsections, which were shifted separately by using a registration algorithm in Suite2p. Brain motion in pre-TTX, pre-photoactivation, and post-LH photoactivation, and post-SLP or SMP photoactivation images was corrected based on mCherry signals by applying the same rigid registration as described above to each XY planar image, where the target image was the mean of high-resolution images. The average of the realigned images was used in subsequent analyses.

### Extraction of GCaMP and PA-GFP signals

GCaMP and PA-GFP signals in individual neurons were assessed through eight steps as described in our previous paper^30^. GCaMP signals were reported as either ΔF/F ((F - F_0_)/F_0_) or *z*-scored F, where F represents the fluorescence intensity at each time point. F_0_ was calculated as the average fluorescence over 6 pre-odor frames, while odor-evoked responses were quantified as the average signal over the 6 time frames covering the odor application period. *z*-scores were calculated across all frames. For the recording from lines labelling specific neurons, 3D VOIs covering individual cell bodies were manually defined based on the mean of motion-corrected images. However, for R12D12, R65C03, R45D04, and SS85243 lines, which label multiple neuron types, VOIs were instead manually defined to cover neurites in specific neuropil regions (the fan-shaped body for the first three lines and the SMP for the latter).

### Details of VOI selection and integration

Cellpose was applied to segment each nuclear-localized mCherry punctum with about 3 μm in diameter at each XY planar image using a cytoplasm model (cyto). Cellpose was run in a 2D segmentation mode. To minimize the contamination of fluorescence from neighboring neurons, VOIs were shrunk by repeating the procedure of eroding the outer most voxels until their size became smaller than 50 % of the original output from Cellpose. Neighboring VOIs in different planes were subsequently integrated based on the relative position and odor responses of VOIs. First, VOIs consisting of more than 4 voxels were selected and Pearson’s correlation between odor responses of these VOIs were calculated. Second, the distance between centers of VOIs were calculated. Finally, VOIs meeting the following criteria were integrated into a single VOI: 1) Pearson’s correlation is above 0.6, and 2) the distance between centers of VOIs is less than 2.2 μm.

### Identification of LH, SLP, and SMP neurons

To detect the cell bodies associated with an increase in PA-GFP fluorescence following photoactivation, the change in PA-GFP fluorescence was assessed with ΔF/F ((F - F_0_)/F_0_) where F_0_ and F are fluorescence before and after photoactivation. Cell bodies with ΔF/F above 1.08 and 0.86, which corresponds to the top 95% level of ΔF/F in the control brains without photoactivation, were defined as LH and SLP/SMP neurons (Supplementary Figure 1C,E).

### Behavioral data analysis

Behavioral analysis was performed using the output from FicTrac software^76^, which calculated ball rotation velocities along the X, Y, and Z axes, corresponding to the fly’s side-step, forward, and turn velocity, respectively. Walking speed was defined as the square root of the sum of side-step squared and forward velocity squared. Rare timepoints in which the instantaneous walking speed was unrealistically high (above 50 mm/s) were not included in the behavioral or combined brain imaging analyses, as they appeared only when Fictrac software crashed. For population imaging experiments, to synchronize the timing of odor application and behavior, an LED emitting 730-nm light was placed within the camera’s field of view and flashed at the onset of odor presentation. The flash was captured in the behavioral video, allowing post hoc alignment of the behavior and the timing of odor applications. For experiments with specific lines (Figure 4, Supplementary Figure 6), synchronization was achieved by recording timestamps from the internal clock of the PC during behavioral recording, and the behavioral timeseries were processed using these timestamps. Behavioral data were then temporally binned and averaged so that the number of time points matched between the neural and behavioral datasets.

For Supplementary Figure 2B,C, 17 flies were presented with 16 odors (4 blocks) including the 8 odors used in the population imaging experiments. For each trial, turn and forward velocities were baselined by subtracting the mean over the pre-odor frames, averaged over the 6 frames after the onset of odor, and then the value for water was subtracted. Values were averaged within a fly and then across flies, with error bars showing the s.e.m. across flies.

To determine the behavioral state prior to odor application, average walking speed was calculated over the 6 frames immediately before odor onset, and trials with values below 1.5 mm/s were classified as “non-walking” as flies were mostly stationary. To determine the behavioral state after odor application, average walking speed was calculated over the 6 frames following odor onset, and trials exceeding 2.0 mm/s in at least one frame were classified as “walking” trials and all the others as “non-walking”. Both thresholds were pre-determined based on the speed distributions pooled across the 9 flies used for population imaging flies (Supplementary Figure 2D). In the flies labelling specific neurons, because the distribution was shifted toward higher speeds (median peak speed 3.6 mm/s), the two thresholds were instead set to 2.0 and 3.0 mm/s based on the speed distributions (Supplementary Figure 2F). The results were qualitatively the same regardless of the exact combination of thresholds used (Supplementary Figures 5A,C and 6C).

### Construction of an encoding model

To examine which behavioral and odor variables each neuron encodes, a linear encoding model was fit to the *z*-scored GCaMP fluorescence of every LH and SNP neuron during odor application (48 trials × 19 frames). Behavioral regressors were the fly’s forward velocity, left and right turning speeds, each convolved with a GCaMP6s kernel, *h*(*t*) = (1 − exp(−*t*/0.26 s)) × exp(−*t*/2.60 s)^35^. Odor regressors were built from the population-averaged odor responses measured in a separate experiment, calculated separately for the LH and the SNP (Supplementary Figure 3A). All regressors were *z*-scored. The model was fit with ridge regression and evaluated by leave-one-block-out cross-validation. Prediction accuracy was the cross-validated *R*² of the full model (Supplementary Figure 3B).

The contribution of each regressor group (odor or behavior) was measured as uniquely explained variance (UEV), the loss in cross-validated *R*² when that group was dropped: UEV_behavior_ = *R*²(full) − *R*²(odor only), UEV_odor_ = *R*²(full) − *R*²(behavior only), UEV_attractive_ = *R*²(full) − *R*²(without attractive odors), and UEV_aversive_ = *R*²(full) − *R*²(without aversive odors). Significance was assessed by permutation (*N* = 500 permutations per recording). A set of regressors was permuted between trials within each block, preserving the within-trial time course and block means of the regressors. For UEV_odor_ and UEV_behavior_, only the sets of behavior or odor regressors were permuted (independent permutations); for *R²*(full), all sets of regressors were permuted together. *P* values were computed as (1 + number of cases where null *R²* or UEV values ≥ observed *R²* or UEV value)/(*N* + 1), and neurons with Benjamini–Hochberg *q* < 0.05 within each recording were counted as predicted above chance (Supplementary Figure 3B).

The fractions of neurons encoding odor only, behavior only, the mix of the two, or others were estimated from the *P* values of the two UEVs with Storey’s method^80^ (λ = 0.5): the fraction without odor or without behavioral information was estimated as the fraction of *P* > λ divided by 1 − λ. Neurons encoding neither variable have two independent, uniformly distributed *P* values, so only a quarter of them are expected to have both *P* values > 0.5; their fraction was therefore estimated as four times the fraction of neurons with both *P* values > 0.5. The fraction encoding both odor and behavior was then 1 − (fraction without odor information) − (fraction without behavioral information) + (fraction encoding neither). Estimates were computed per fly and averaged across flies (Supplementary Figure 3E). Unlike classification at a significance threshold, which underestimates neurons encoding both variables because both tests must reach significance, this estimate does not depend on a threshold.

### Analysis of sensorimotor and state neurons

As a step to identify sensorimotor neurons in the LH and SNP, a four-class decoding was performed using error-correcting output codes (ECOC) with a one-vs-all coding design, in which each of the four classes was assigned one binary linear SVM classifier (ridge-regularized) trained to discriminate one class from the remaining three. Data from the LH and SNP were pooled. For a given trial, each binary learner produced a signed score reflecting its distance from the decision boundary. For each class, the hinge loss function, max(0, 1 − *m*·*s*)/2, was averaged across the four binary scores, where *m* is the expected sign (+1/−1) for that class-learner pair and *s* is the binary learner’s score; the class with the lowest average loss was taken as the predicted class.

Balanced accuracy was evaluated by leave-one-trial-out cross-validation for actual labels and label-shuffled controls. Model weights were used to define sensorimotor neurons: for each binary learner, neurons were ranked by signed SVM coefficient, and the top 5% by weight were defined as class-specific, sensorimotor neuron types (allowing multi-group membership). In Figure 2G, the overlap between the four types of sensorimotor neurons (overlap ratio) was quantified per fly using the Jaccard index, the ratio of the number of shared neurons to the total number of unique neurons across both types. The index was calculated for all six pairs of neuron types and averaged.

To analyze neural activity during spontaneous behavior, the initial 10-min of GCaMP recording without odor stimulation was used to characterize the activity of subsequently identified sensorimotor neurons. Fluorescence was *z*-scored per neuron over 10 min (600 frames). The Pearson correlation of fluorescence with forward velocity and with turning speed (the absolute angular velocity) was calculated for each neuron. The correlation coefficients were averaged over each type of sensorimotor neurons within a fly (Supplementary Figure 2E).

To test whether pre-odor neural activity predicts subsequent behavioral outcome (walking/non-walking), *L*2-regularized linear SVM decoders were trained on pre-odor neural activity and evaluated by balanced accuracy against label-shuffled controls using leave-one-trial-out cross-validation. Attractive and aversive odor trials were used separately to decode behavioral outcome (Figure 3A). Neurons with the largest positive and negative weights (top and bottom 5%) in a decoder trained on attractive odor trials with LH and SNP neurons pooled were defined as walking-state and non-walking-state neurons. In Supplementary Figure 5E, the overlap between sensorimotor neurons (any of the four types) and state neurons (either type) was expressed per fly as percentages of all LH and SNP neurons and averaged across flies. The mean activity (*z*-scored F) of each state neuron type during the pre-odor period was taken as the response variable, giving one value per attractive odor trial. This value was fit by linear regression (ordinary least squares) with four predictors entered together: the behavioral outcome of the current trial (walking vs. non-walking), the behavioral outcome of the preceding trial, the value of the preceding odor (attractive +1, neutral 0, aversive −1) and the pre-odor walking speed (*z*-scored across trials) during the current trial. Only trial pairs in which both the current and the previous trials had a pre-odor walking speed below the threshold were used. The model was fit separately for each fly, and the resulting regression coefficients were compared across flies (Figure 3C). Because the two state neuron types were themselves defined by a decoder trained on pre-odor activity, statistical significance was assessed against a selection-matched null: the walking labels were shuffled, the same decoder was refit, new top and bottom 5% groups were selected, and the entire regression was repeated, yielding a null distribution of coefficients that carries the same selection bias as the observed data (10,000 shuffles). The two-sided empirical *P* value was computed as (*k* + 1)/(*N* + 1), where *k* is the number of null medians whose absolute value equaled or exceeded that of the observed median across flies and *N* = 10,000 is the number of shuffles; the smallest attainable *P* value is therefore 1/(*N* + 1) < 1 × 10^−4^. To examine how far in advance state neurons carry information about attractive odor-evoked behavior, a frame-by-frame ROC analysis was conducted (Figure 3D). Specifically, the *z*-scored F of each state neuron type was averaged across neurons to give one trace per trial, and the area under the ROC curve (AUC) discriminating the behavior of the current trial (walking or non-walking) was computed at every frame. The AUC was computed separately for each fly from its own trials and then averaged across flies. The activity was taken either from the same trial (*t*) or from the one or two trials earlier (*t*−1 and *t*−2). Trial *t* was always an attractive odor trial. The AUC at *t*−1 and *t*−2 was calculated only from neutral or aversive odor trials, because state neurons were selected using attractive odor trials and including them would bias the AUC. Statistical significance was assessed against a selection-matched null generated as described above: within each fly, the walking labels were shuffled, the state neurons were reselected and the AUC was recomputed with the actual labels, and the shuffled AUCs were averaged across flies in the same way as the observed AUCs (10,000 shuffles). For each frame, the two-sided empirical *P* value was computed as 2 × min(*k*_low_ + 1, *k*_high_ + 1)/(*N* + 1), where *k*_low_ and *k*_high_ are the numbers of null values smaller than or equal to, and larger than or equal to, the observed AUC, respectively. The resulting empirical *P* values were corrected across frames within each group using the Benjamini–Hochberg FDR.

Signal correlation was calculated using the mean odor-evoked responses of each neuron across 6 odors (Supplementary Figure 4). Noise correlation was calculated as follows. For each of the 3 attractive and 3 aversive odors, the mean response across 6 trials was subtracted from the response in each trial to obtain residuals. Correlation between neurons was then computed using these residuals for each odor. Finally, the correlation coefficients were averaged across the 6 odors to obtain the noise correlation for each neuron pair. Signal–noise correlation slopes were calculated by performing linear fitting between signal and noise correlation for neuron pairs in the LH, SLP, and SMP.

### Identification of specific sensorimotor and state neuron types

Whether neurons labeled in each of the 27 specific driver lines showed sensorimotor or state neuron-like response properties was assessed by their ability to discriminate between walking from non-walking trials. For each line, *z*-scored F during pre-odor period and ΔF/F after odor application were calculated. Each score was then processed in two ways, as the difference between walking and non-walking trials (Supplementary Figure 6A,B, left) and as the AUC discriminating between walking and non-walking trials (Supplementary Figure 6A,B, right).

Both were computed separately for attractive and aversive odor trials. Genetic lines whose odor-evoked activity discriminated walking from non-walking trials in attractive odor trials but not in aversive odor trials were taken as candidate attractive sensorimotor neurons, and the converse as candidate aversive sensorimotor neurons; genetic lines showing the opposite sign of discrimination were taken as candidate anti-sensorimotor neurons (Supplementary Figure 6A). Genetic lines whose pre-odor activity discriminated the two behavioral outcomes while their odor-evoked activity did not were taken as candidate walking-state neurons when the AUC in pre-odor period was above 0.5, and as candidate non-walking-state neurons when it was below 0.5 (Supplementary Figure 6B). Candidate neurons shown as filled dots in Supplementary Figure 6A,B (red for sensorimotor and anti-sensorimotor, blue for state neurons) were used for optogenetic experiments.

### Optogenetic Manipulation

For behavioral experiments involving optogenetic activation of CsChrimson (Figure 4 and Supplementary Figure 6), flies were prepared in the same way as for two-photon imaging, except that the cuticle above the head was not removed. Two days prior to the behavioral experiment, flies were transferred to a medium with 0.2 mM ATR (Sigma-Aldrich, Cat#R2500). A 660 nm LED (M660L4, Thorlabs) was directed to the brain through the objective lens. Light was delivered at 3-8 μW/mm^2^.

To test whether candidate sensorimotor neurons evoke behavior (Figure 4D–F and Supplementary Figure 6D), light was delivered for 7 s while air was continuously applied. Each experiment consisted of 24 trials divided into 4 blocks of 6 trials, in which light was on during the second and fourth blocks.

To test whether candidate anti-sensorimotor neurons suppress odor-evoked behavior in a value-dependent manner (Supplementary Figure 6E–H), attractive or aversive odors were applied for 4 s while light was delivered for 8 s starting at odor onset. Each experiment consisted of 36 trials divided into 6 blocks of 6 trials, with light-on and light-off blocks alternating; the order was reversed between flies to remove bias in orders.

To test whether candidate walking- and non-walking-state neurons promote or suppress subsequent odor-evoked behavior in a value-dependent manner (Figure 4G–I and Supplementary Figure 6I–L), light was delivered for 6 s ending 1 s before the onset of a 4-s attractive or aversive odor. Each experiment consisted of 36 trials divided into 6 blocks of 6 trials, in which the first three blocks were light-on for half of the flies and the last three for the other half. This protocol is less affected by the lasting effect of stimulating state neurons compared to the one where light-on and light-off blocks are alternated.

Light-on and light-off trials were compared per fly by a paired *t*-test on the percentage of walking trials, forward velocity and turning speed, with Holm correction across the three measures. The test was one-tailed in the direction predicted by each neuron type before the experiment – an increase for sensorimotor and walking-state neurons, and a decrease for anti-sensorimotor and non-walking-state neurons – and two-tailed for the genetic controls, for which no direction was predicted. For one-tailed tests, *P* values are one-sided, whereas the 95% confidence intervals of the mean difference are two-sided (Supplementary Table 3).

### Connectome data and the sign of synaptic connection

The FlyWire/FAFB whole-brain connectome (latest version 783)^48,81^, reconstructed from the electron microscopy volume of ref. 82, was used for analyses. Synapses and their partners were detected automatically^83,84^, and the cell-type annotations followed^85^. The number of synapses from neuron *j* onto neuron *i* is denoted by *c_i←j_*. Cholinergic and GABAergic neurons were defined as excitatory ℰ and inhibitory ℐ, and each neuron was assigned a presynaptic sign *ς_i_* = +1 for *i* ∈ ℰ and *ς_i_* = −1 for *i* ∈ ℐ. Each neuron’s transmitter was taken from the experimentally determined label the connectome records for it, *known_nt* in FlyWire, falling back on the machine-learning based prediction of ref. 86, *top_nt*, only where no such label exists. The remaining glutamatergic, aminergic, peptidergic and unknown neurons were excluded from the analysis by setting *ς_i_* = 0. Neurons in the optic lobes were also excluded.

### Conductance-based spiking model

A conductance-based (COBA) leaky integrate-and-fire model was used to identify flip-flop motifs (Figure 5A, Supplementary Figure 8) and to simulate the integrated model (Figure 5H,I). Each neuron *i* has membrane potential *V_i_* that evolves according to the standard leaky integrate-and-fire dynamics,

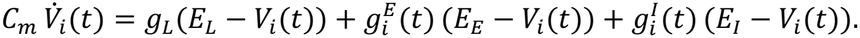

A spike is emitted when *V_i_* reaches *V*_th_, after which *V_i_* is reset to *V_r_* and held there for a refractory time *τ*_ref_. The excitatory and inhibitory conductances 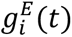 and 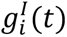 evolve according to the presynaptic spikes of the excitatory and inhibitory neurons,

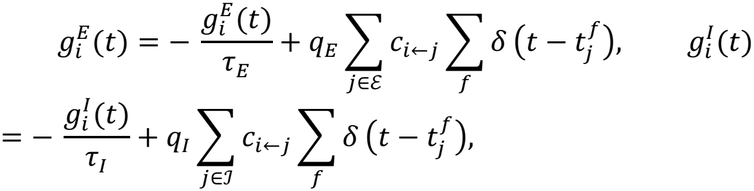

where *τ_E_* and *τ_I_* are the decay times of the excitatory and inhibitory conductances, 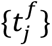 are the spike times of neuron *j*, and *q_E_* and *q_I_* are the peak conductances of individual excitatory and inhibitory synapses.

Biophysical constants were set following Someya et al.^30^ unless otherwise specified. The refractory time was *τ*_ref_ = 2 ms^87^. The leak conductance of *g_L_* = 1 nS and the membrane capacitance of *C_m_* = 10 pF set the membrane time constant as *τ_m_* = *C_m_*/*g_L_* = 10 ms, comparable to the timescale inferred by measured membrane resistance and capacitance (17.2 kΩ cm^2^ × 0.6 *μ*F/cm^2^ = 10.3 ms)^87^. Here, unlike Someya et al.^30^, *g_L_* and *C_m_* were set to the same value for every neuron, corresponding to a uniform membrane area of *C_m_*/(0.6 *μ*F/cm^2^) ≈ 1670 *μ*m^2^, which matches the typical size of lateral horn neurons reported by Liu et al.^87^. The reversal potentials were set to *E_L_* = −65, *E_E_* = 0 and *E_I_* = −75 mV^87,88^. The spike threshold and the reset membrane potential were *V*_th_ = −40 and *V_r_* = −55 mV. The synaptic conductances decayed as single exponentials with *τ_E_* = 5 and *τ_I_* = 10 ms^87,89^, an abstraction of the bi-exponential waveforms of ref. 30. The peak excitatory conductance was set to *q_E_* = 0.055 nS as measured in ref. 87 and the peak inhibitory conductance was set to *q_I_* = 0.10 nS as in ref. 30. Unlike Someya et al.^30^, transmission delays were neglected for simplicity. Eq. (1) was integrated by a forward Euler method with a step size of *dt* = 0.1 ms.

### Identification of mutually inhibitory flip-flop motifs in the connectome data

Mutually inhibitory flip-flop motifs were identified in three steps; detection of candidates from the connectome (step I), simulation of their dynamics (step II), and merging functionally confirmed motifs (step III). A summary of these steps is explained with illustrations in Supplementary Figure 8.

### Detection of candidate flip-flop motifs from the connectome (Step I)

A flip-flop requires two pools of neurons that inhibit each other more than themselves. For a symmetric connectivity matrix *M* and an assignment of pool *x_i_* ∈ {+1, −1} for each neuron *i*, a quadratic form *x*^T^*Mx* = ∑*_ij_ M_ij_ x_i_x_j_* represents the imbalance in connectivity, within-pool minus between-pool connectivity, since same-pool and between-pool pairs contribute +*M_ij_* and −*M_ij_*. Therefore, taking *M* to be the inhibitory connectivity, detection of a flip-flop candidate corresponds to setting an assignment *x* for neurons that minimizes *x*^T^*Mx*. This represents the classical maximum-cut problem^90^ where splitting a set of neurons into two pools is called a cut, and its weight, defined as the total connectivity between pools, 1/4 ∑*_ij_ M_ij_* (1 − *x_i_x_j_*) = 1/4 (∑*_ij_ M_ij_* − *x*^T^*Mx*), is maximized exactly when the imbalance *x*^T^*Mx* is minimized.

As the connectome is directed, *w_i←j_* is not equal to *w_j←i_* in general, which precludes the application of a standard algorithm for solving the above problem. To overcome this issue, a symmetric *M* was built by taking the geometric mean of the two directions, 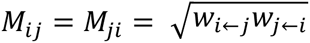, which keeps only reciprocal connections required for mutual inhibition. The detection of candidate flip-flop by minimization of *x*^T^*Mx* was run under two weight conventions, the raw synapse count and the input-normalized weight, and the union was taken as candidates. These two conventions correspond to the sparse- and dense-activity limits of the effective functional connectivity in a conductance-based neuron: whereas a presynaptic spike affects the membrane potential in proportion to its synapse count when the total synaptic conductance is small compared with the leak conductance, it affects in proportion to its relative share of the synaptic input when the total synaptic conductance is large^91–93^.

With this symmetric *M*, the imbalance *x*^T^*Mx* was minimized to obtain candidate pool pairs with negative imbalance, i.e. more between-pool inhibition than within-pool inhibition. Because the minimization of *x*^T^*Mx* with respect to the hard, discrete assignment *x* ∈ {±1}*^N^* is NP-hard^90^, the standard spectral relaxation was used^94^ where discrete assignment is relaxed to a soft, continuous real vector *x* ∈ ℝ*^N^* of unit norm, ∥ *x* ∥ = 1, whose sign indicates the pool that a neuron belongs to and whose magnitude reflects how reliably the neuron belongs to that pool.

Over such vectors, the imbalance *x*^T^*Mx* equals the eigenvalue *λ_m_* of *M* at each eigenvector *x* = *v_m_*, so that it is minimized by taking *x* to be the eigenvector with the smallest eigenvalue. Beyond the smallest eigenvalue, every eigenvector with *λ_m_* < 0 was taken as a separate candidate, since additional eigenvectors can recover candidates from different parts of the graph^95^. For each such eigenvector, neurons with large weight |*v_m,i_*| ≥ *ρ*max*_j_*|*v_m,j_*| at *ρ* = 0.05 were kept, up to a cap of 50 neurons, and assigned to one of the two neuronal pools (*I*_1_ and *I*_2_) by the sign of *v_m,i_*. Because the sign of an eigenvector is arbitrary, the labels *I*_1_ and *I*_2_ are exchangeable. As one mode can include several motifs that do not inhibit one another, each strongly connected component of the between-inhibition graph was taken as its own motif. This procedure detected 4386 candidate motifs.

This step is recall-oriented; precision was left to the test by spiking dynamics in the next step.

#### Simulation of the dynamics of flip-flop motifs (step II)

Motifs that showed flip-flop dynamics in the spiking model were retained, and the minimal set of neurons that realized flip-flop behavior was identified by removing non-bistable neurons whose absence did not affect the bistability of the motif. The dynamics of neurons involved in each flip-flop motif were simulated using the connectivity constrained by the connectome and the model of Eqs. (1)–(2). Every neuron received the same external excitation from 600 excitatory synapses, the rounded mean number of cholinergic synapses a GABAergic neuron receives across the connectome, driven by independent Poisson trains at 2 Hz per synapse. A tonic excitatory conductance of 0.45 nS per neuron was added, because the synaptic input alone leaves a cell subthreshold. No external inhibition was given.

Flip-flop dynamics were tested with a cued working-memory protocol. Each simulation consisted of cue and delay periods where either I1 or I2 was activated by injecting excitatory and inhibitory currents into I1 or I2 during the cue periods (0.5 s). These currents were removed during the delay periods (2 s). The specific sequence of periods was as follows: I1 activation, delay, I2 activation, delay, I1 activation, and delay. Each neuronal pool was activated by driving an upstream neuron at 90 Hz contacting one pool through 25 excitatory synapses and the opposite pool through 25 inhibitory synapses. The first cue initializes the state, and bistability was examined in the second and third delay periods. The state was required to be maintained in every 1 s window. Each neuron’s minimum and maximum rates were recorded over those windows when its own and opposite pool was cued, respectively, to examine a maintained rate throughout the windows. A neuron is called *bistable* when its maintained rate during the cued window exceeds its rate under the opposite cue by a factor of three and lies in [5,100] Hz whenever its own pool is cued. A motif was retained when each pool retained at least one bistable neuron.

The motif was required to satisfy this criterion in at least eight of ten noise realizations. To enhance the throughput, candidates were pre-screened at a 2 s hold with 0.5 s maintenance windows and one noise realization, and discarded if they did not show flip-flop dynamics.

The non-bistable neurons within each motif were then removed one by one. Non-bistable neurons were removed only if the reduced motif still retained a bistable neuron in both pools. Bistable neurons were re-identified after each removal, as removal of neurons can alter the dynamics of other neurons. Motifs screened at a 2 s hold were further tested at longer holds and kept when survived. Of the 4386 candidate motifs, 1215 were confirmed at the 2 s hold. These were then re-tested with independent noise at 2, 10 and 60 s, each hold keeping only the survivors of the one before it, which left 962, 415 and 218 motifs. The motifs that met the criteria at 60 s holds were finally selected to match the timescale of history bias encoded in the states neurons we identified.

#### Merging functionally confirmed motifs (Step III)

The motifs detected so far can overlap heavily from two reasons. First, similar motifs can be extracted from two weight conventions used during the detection procedure. Second, because eigenvector support grows from sparse to dense as the eigenvalue approaches zero, a sparser one with more negative-eigenvalue can be a sub-motif of a denser one with less negative-eigenvalue. The motifs were therefore merged by the overlap of their constituent bistable neurons. Pairs were merged in decreasing order of the fraction of shared neurons, the number of neurons shared in two motifs divided by the number of neurons in the smaller motif. The process was stopped when the fraction of shared bistable neurons was 0.5 or less. Merging in this order builds a tree of progressively larger unions. At every union the two pools were re-derived by the spectral bipartition used at detection and the motif was confirmed with simulation according to the same protocol and rule described above.

Merging was repeated on the confirmed groups, keeping each union that held two states, until every qualifying pair had been tested. The largest confirmed group each motif belongs to was kept. This resulted in the selection of 108 merged motifs, which were used in all the subsequent analyses.

### Estimation of signed di-synaptic effective coupling

For the analyses in Figure 5A–G, only up to di-synaptic inputs were considered to estimate the total drive to each neuron. Activity was propagated along each path with a linear activation and no recurrence, giving the effect on a neuron *i* from neuron *j* as the monosynaptic path plus every di-synaptic path through an intermediary *x*:

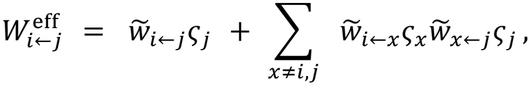

Following ref. 96, the input-normalized weight *w̃* was used here because a product of raw synaptic counts along a path diverges without normalization. Connections with more than 5 synapses were considered. For evaluating the effect between sets of neurons *S* and *T*, the effect was summed over all the pairs, 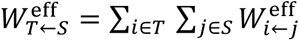

### Wiring of flip-flops to state and sensorimotor neurons (Figure 5B,C,D,E)

The analysis started by finding the flip-flops that are wired to the specific state and sensorimotor neurons identified in the experiments. A flip-flop was considered to be associated with a sensorimotor neuron *T* when *T* is reached from the bistable neurons within the motif, and with a state neuron *S* when the bistable neurons are reached from *S*, in each case within two synaptic hops. A connection of this kind only establishes that the motif can affect the sensorimotor neuron or be affected by the state neurons, and not the net effect (excitatory or inhibitory) of state neurons on sensorimotor neurons via the motif.

The key to determine this net effect is to assess the differential interaction between state/sensorimotor neurons and each of the inhibitory neuronal pools I1 and I2 comprising the flip-flop motif. The differential coupling between inhibitory pools and a sensorimotor neuron SM*_i_* was measured as 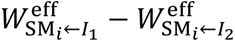, each term summed over the neurons of that pool. Similarly, the differential coupling between a state neuron ST*_j_* and inhibitory pools was measured as 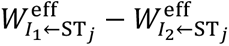. The product of the two signs gives the effect of ST*_j_* on SM*_i_* through the motif, with positive and negative values indicating excitation and inhibition.

### Odor-value tuning of sensorimotor input (Figure 5F,G)

To determine whether feedforward olfactory wiring accounts for the value selectivity of sensorimotor neurons, the effective di-synaptic input they receive from projection neurons (PNs) in response to each odor was calculated and compared with the value of corresponding odors determined by behavioral experiments. The olfactory input to a sensorimotor neuron *i* was modelled as linear propagation of the standardized activity of the PNs, 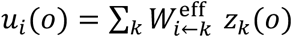, for the six odors *O* used in this study. Here *z_k_*(*o*) = (*a_k_*(*o*) − *μ_k_*)/*σ_k_* standardizes the odor-evoked response *a_k_*(*o*) of PNs in glomerulus *k* across the odor set, with *μ_k_* and *σ_k_* denoting its mean and standard deviation over *O*. The odor value was taken directly as the behavioral valence index reported by Badel et al.^17^ except that the sign was reversed so that larger values indicate attraction *u_i_* was then correlated with *y* across *O*.

### Simulation of a minimal circuit model for sensorimotor computation (Figure 5H,I)

The three circuit motifs described in Figure 5B–G were combined to build a connectome-guided, conductance-based spiking network model to examine how state and sensorimotor neurons interact within a circuit.

Besides state and sensorimotor neurons, the network comprised two mutually inhibiting neuronal pools I1 and I2 of *n_I_* = 3 neurons each, coupled all-to-all between the pools and not within them. A set of *n*_state_ = 5 excitatory state neurons excited I1, and a single sensorimotor neuron, *n*_SM_ = 1, was inhibited by I2 and excited by odors, so that sensorimotor neuron fires only when I2 is silent and an odor is present. Network parameters are set according to connectome medians over the confirmed flip-flop units (Supplementary Table *2*), with some exceptions noted in the table. Although couplings between state/sensorimotor neurons and I1/I2 are mainly di-synaptic in the actual connectome, for simplicity, they are reduced here to direct couplings.

State neurons received a triangular ramp input that rises from zero to 100 Hz over 2 s and falls back to zero over the following 2 s. The conclusion of simulation does not depend on the exact dynamics of state neurons. The odor was present from 4 to 6 s. Firing rates were computed in 20 ms bins and smoothed with a 180 ms moving average for display. The winning probability of a pool was the fraction of trials, per time bin, in which the firing rate of its constituent neurons exceeded that of the neurons in the other pool.

The simulation in Figure 5H,I considered walking state neurons and not non-walking-state neurons. Both walking and non-walking conditions started with I2 winning and SM being silent, obtained by driving I2 for 0.5 s with its background input raised to 10 Hz and letting the network settle for 3 s at the spontaneous rate of Supplementary Table *2*. In the non-walking condition, the state neurons stayed silent, and in the walking condition, they received the ramp with an onset time drawn uniformly over the trial. 100 trials per condition were run, and the mean and standard deviation across them were reported.

The simulation in Supplementary Figure 7E considered both walking and non-walking state neurons, the latter of which excited I2 in a manner symmetric to walking state neurons. The walking condition started with I2 winning with the ramp given to state neurons. The non-walking condition started with I1 winning with the ramp given to the non-walking state neurons. One trial was drawn per condition.

### Statistics

Sample sizes were generally predetermined based on the effect size and variability of data observed in pilot experiments. Corrections for multiple comparisons were performed where appropriate. Data distribution was assumed to be normal. For permutation tests, empirical *P* values were computed as (*k* + 1)/(*N* + 1), where *k* is the number of null values at least as extreme as the observed value and *N* is the number of shuffles. Test statistics, degrees of freedom, exact *P* values, mean differences with 95% confidence intervals and effect sizes (Cohen’s *d*_z_, the mean of the paired differences divided by their standard deviation) for all tests are listed in Supplementary Table 3. Neither randomization nor blinding was performed during experiments or data analysis.

## Acknowledgements

We thank Y. Aso, A. Moore, G. Rubin and the Bloomington Stock Center for fly stocks, S. Namiki for information on DNp44 line, and H.M. Shiozaki and T. Fujiwara for comments on the manuscript. We are grateful to members of the Kazama laboratory for their support and comments on the manuscript.

This study was supported by the RIKEN Junior Research Associate (JRA) program, the JEES Mitsubishi Corporation Scholarship, the Nissin Foods Ando Momofuku Scholarship, the TOBE MAKI Foundation Scholarship, and the JSPS Research Fellowship for Young Scientists (JP23KJ0372 to Y.S.K. and JP26KJ0406 to K.N.), RIKEN special postdoctoral researcher program to K.N. and B.-W.C., grants from Japan Society for the Promotion of Science (26K02119 to M.S., JP21H04789, JP26H02402 to H.K.), Japan Science and Technology Agency (ACT-X JPMJAX24LC to K.N. and CREST JP24028095 to H.K.), Toray Science Foundation (23-6402), RIKEN, Kao Corporation, and Asahi Corporation to H.K.

## Author contributions

Y.S.K. and H.K. designed the study, and M.S., D.Y., and H.K. supervised the project. Y.S.K. performed all experiments and data analyses, except for the connectome analysis and modeling, which were performed by K.N. B.-W.C. developed the software used in the experiments. Y.S.K., K.N., and H.K. wrote the manuscript.

## Correspondence

Correspondence and requests for materials should be addressed to Hokto Kazama.

## Supplementary Information

**Supplementary Figure 1.**
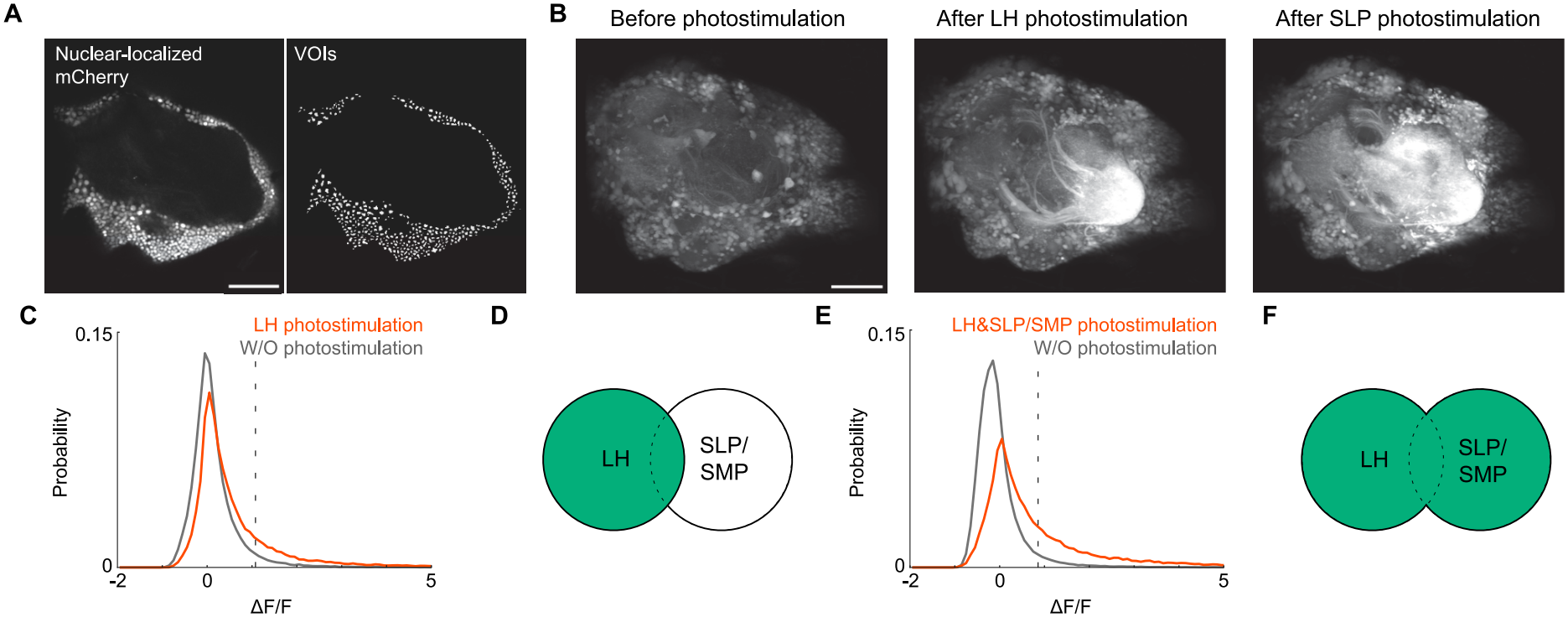
Comprehensive identification of LH, SLP, and SMP neurons. **A**, Nuclear-localized mCherry signals (left) and VOIs (right) used to quantify the activity of individual neurons. **B**, Orthogonal-projection images of green fluorescent signals in a hemibrain before photostimulation (left), after photostimulation in the LH (middle), and after photostimulation in the SLP (right). **C,E**, Histograms of changes in PA-GFP fluorescence in cell bodies after photostimulation in the LH (C) and SLP or SMP (E). Cell bodies with ΔF/F above 1.08 (C) and 0.86 (E), which corresponds to the 95th percentile of ΔF/F distribution in the control brains without photostimulation (dashed line), are defined as LH neurons (C), and SLP or SMP neurons (E). To aid the comparison between two distributions, the x-axis is truncated at ΔF/F = 5, which includes 97.8% and 95.4% of the photostimulated data (left and right panels, respectively) and 99.9% of the control data in both panels. **D,F**, Schematics of neuronal populations labeled in (C) and (E) respectively. Scale bars in (A) and (B) represent 50 μm.

**Supplementary Figure 2.**
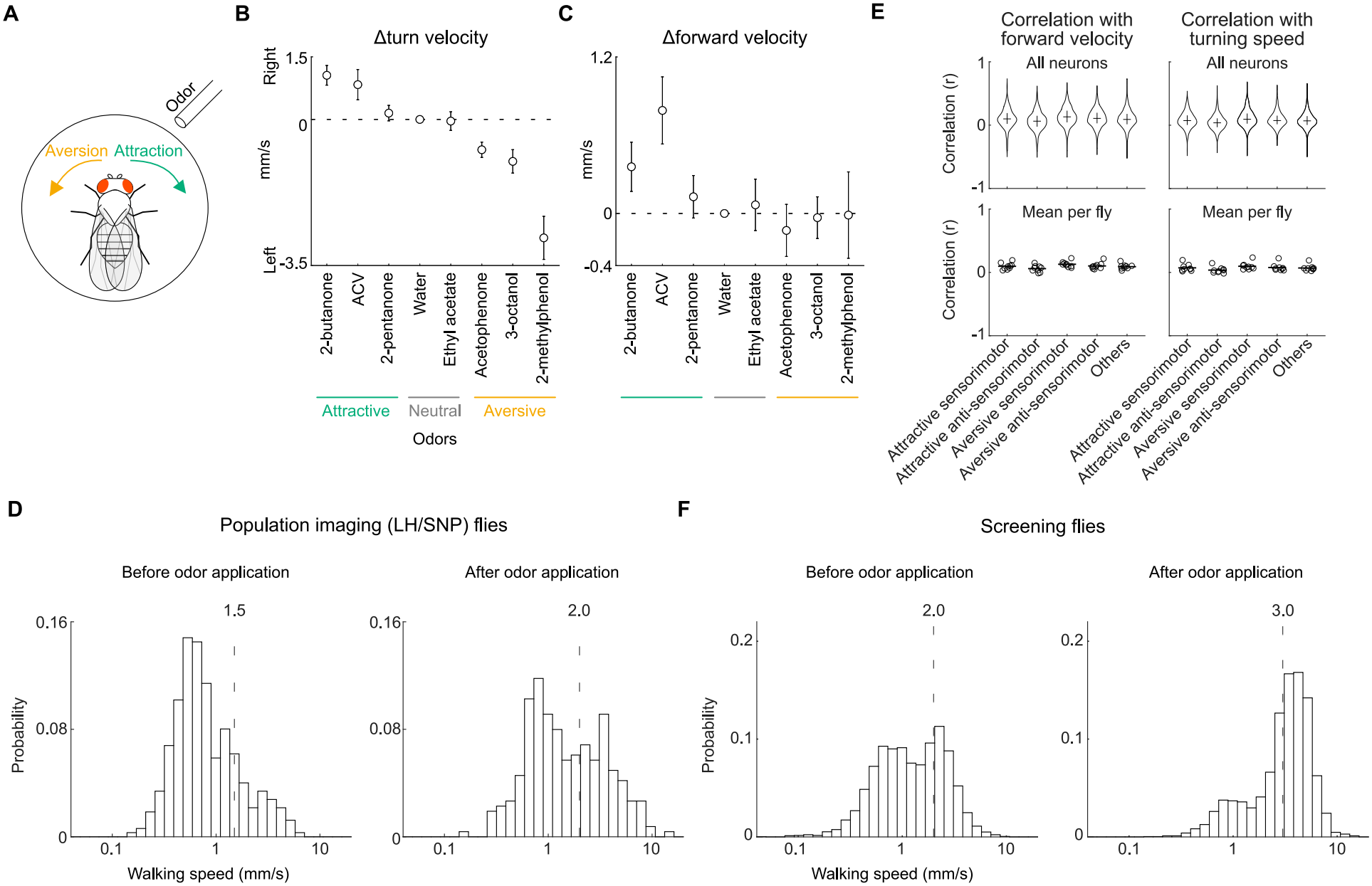
Characterization of odor-evoked and spontaneous behaviors. **A**, Schematics illustrating the experimental setup for observing odor-evoked behavior of flies walking on a ball. The odor tube is placed 45 degrees to the right with respect to the fly’s heading direction; this configuration tends to induce right and left turns to attractive and aversive odors. **B,C**, Behavioral responses of flies to odors whose values were quantified in a previous flight experiment^17^. The plot shows changes in turn velocity (left) and forward velocity (right) from baseline, normalized by subtracting the value of water. Data are an average over 6 s following odor application. *n* = 17 flies. Flies showed more right turn and forward movement to attractive odors and more left turn and backward movement to aversive odors. **D**, Distribution of walking speed before (left) and after (right) odor application in flies used for population imaging (LH/SNP). Left panel includes all the trials for attractive and aversive odors whereas right panel includes trials in which the baseline speed was lower than the threshold before odor application. **E**, Correlation of activity of each neuron type with forward velocity (left) and with turning speed (right) during spontaneous behavior (see Methods). Top, all neurons pooled across flies (vertical bar, interquartile range; horizontal line, median); bottom, mean of each fly (horizontal line, mean across flies; n = 9 flies). **F**, Same distribution as in (D) but for 27 genetic lines used for screening in Figure 4. Because the distribution could not be separated into two by GMM, and distributions are shifted to the right compared to (D), behavioral thresholds were determined by different criteria (see Methods).

**Supplementary Figure 3.**
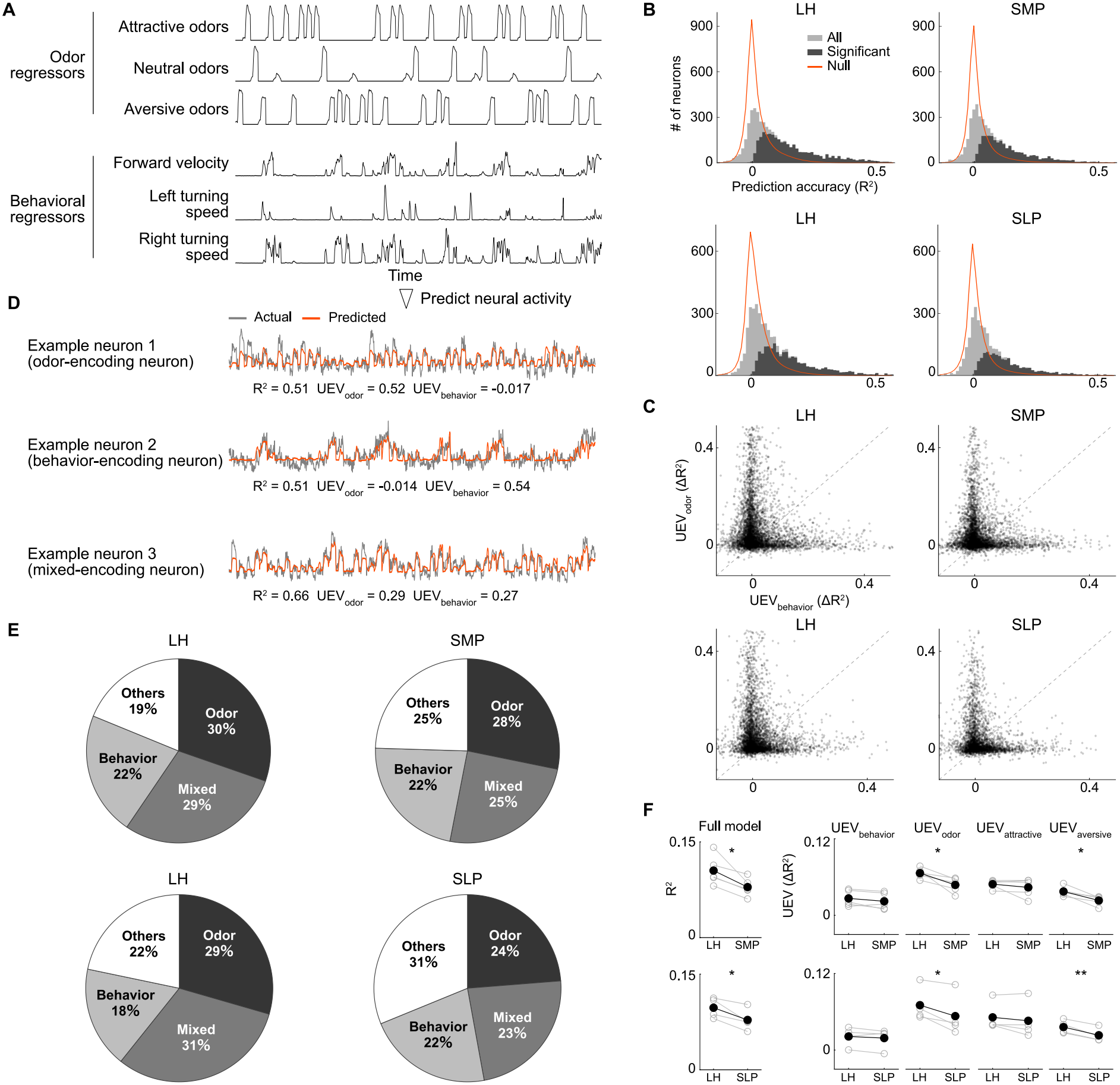
LH, SLP and SMP neurons encode odor, behavior, and mixed information. **A**, Odor and behavioral regressors used to build an encoding model of neural activity for each neuron. Odor regressors correspond to an average odor response of LH and SMP neurons recorded in a separate experiment (see Methods). Behavioral regressors are actual behavior of each fly convolved with a kernel reflecting the slow dynamics of GCaMP6s signals. **B**, Distribution of prediction accuracy of a model for each neuron in the LH and SMP (top) and in the LH and SLP (bottom). Light gray, all neurons in each region; dark gray, neurons above the null distribution (Benjamini–Hochberg *q* < 0.05); red line, null distribution pooled across neurons and permutations, scaled to the number of neurons (see Methods). **C**, Scatter plot showing the relationship between UEV_behavior_ and UEV_odor_ in the LH and SMP (top) and in the LH and SLP (bottom). **D**, Actual (gray) and predicted (red) activity of representative odor-encoding (top), behavior-encoding (middle), and mixed-encoding (bottom) neurons. **E**, Percentage of odor-, behavior- and mixed-encoding neurons and of neurons encoding neither in the LH and SMP (top; average across *n* = 5 flies) and in the LH and SLP (bottom; average across *n* = 4 flies) (Storey’s method; see Methods). **F**, Comparison of R^2^ in full model (left), and UEV_behavior_, UEV_odor_, UEV_attractive odors_, and UEV_aversive odors_ between the LH and SMP (top) or the LH and SLP (bottom). Each data point is an average across neurons in each fly. Gray lines indicate data from individual flies and black lines indicate an average across flies. The SLP and SMP showed a similar tendency: representing less information about aversive odors compared to the LH. Two-sided paired *t*-test (*n* = 5 flies for LH vs SMP and 4 flies for LH vs SLP); \**P* < 0.05, \*\**P* < 0.01. LH vs SMP: R^2^, *P* = 0.026; UEV_behavior_, *P* = 0.13; UEV_odor_, *P* = 0.029; UEV_attractive odors_, *P* = 0.36; UEV_aversive odors_, *P* = 0.015. LH vs SLP: R^2^, *P* = 0.039; UEV_behavior_, *P* = 0.39; UEV_odor_, *P* = 0.042; UEV_attractive odors_, *P* = 0.28; UEV_aversive odors_, *P* = 0.0067. The data are from the same 9 flies as in Figure 1.

**Supplementary Figure 4.**
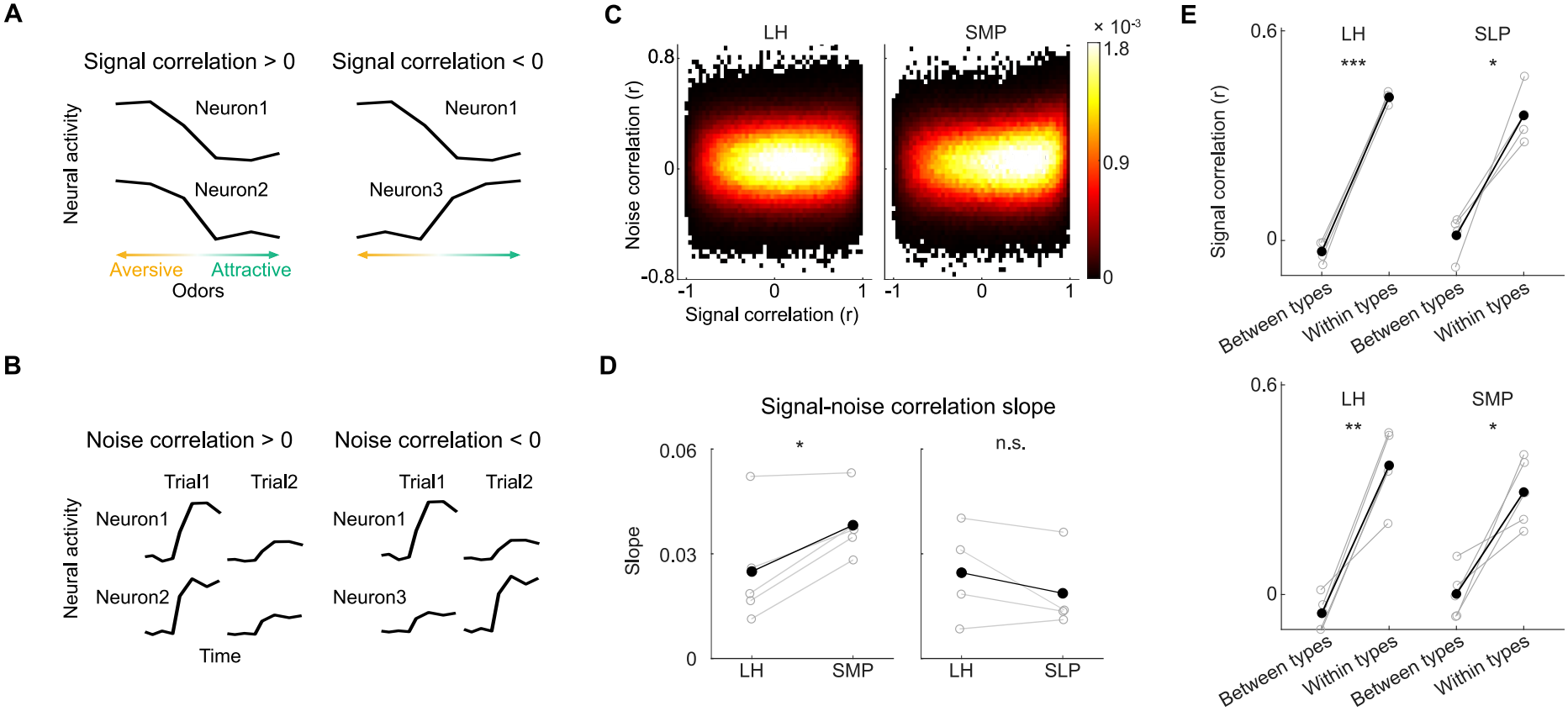
SMP neurons with similar tuning exhibit tighter co-fluctuations. **A,B**, Schematics illustrating signal correlation (A) and noise correlation (B) of neuronal activity. **C**, Scatter plots of the relationship between signal and noise correlations of all neurons in an example fly in the LH and SMP. Color scale represents normalized count density. **D**, Signal-to-noise correlation slopes, compared between the LH and SMP (left) and between the LH and SLP (right) (*n* = 5 and 4 flies, respectively; LH vs SMP, *P* = 0.017; LH vs SLP, *P* = 0.25). **E**, Mean signal correlation is higher between same types than different types of sensorimotor neurons in all the tested brain regions (LH/SLP cohort, *n* = 4 flies: LH, *P = 1.6* × 10^−4^; SLP, *P = 0.016*; LH/SMP cohort, *n* = 5 flies: LH, *P = 0.0020*; SMP, *P* = 0.013). Two-sided paired t-test; \**P* < 0.05, \*\**P* < 0.01, \*\*\**P* < 0.001; n.s., not significant.

**Supplementary Figure 5.**
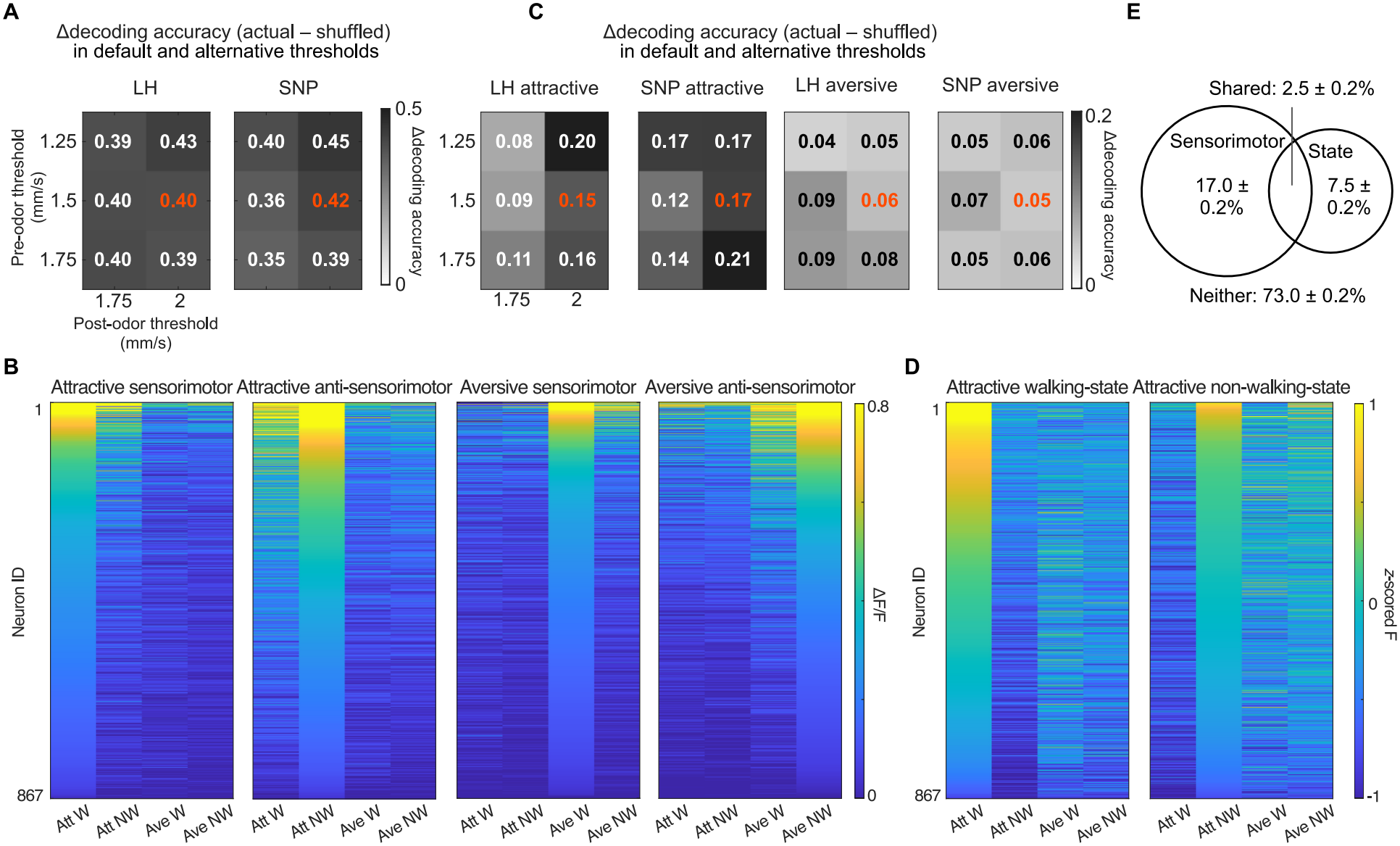
Activity of individual sensorimotor and state neurons, overlap between sensorimotor and state neurons, and threshold dependence of decoding. **A**, Difference in decoding accuracy of odor-evoked behavior between actual and shuffled data (actual − shuffled) for each combination of pre- and post-odor walking-speed thresholds in the LH and SNP (related to Figure 2D). Default thresholds were 1.5 mm/s (pre-odor) and 2.0 mm/s (post-odor). Alternative thresholds were chosen within the range where no fly was excluded from the analysis. The default threshold combination is shown in red. Decoding accuracy is not sensitive to the selection of walking-speed thresholds. **B**, Activity of individual sensorimotor neurons in attractive walking (att W), attractive non-walking (att NW), aversive walking (ave W), and aversive non-walking (ave NW) trials. Activity was quantified as ΔF/F following odor application. **C**, Same as (A), but for decoding of odor-evoked behavior (walking versus non-walking) using the pre-odor activity in attractive and aversive odor trials (related to Figure 3A). **D**, Same as (B), but for state neurons. Activity was quantified as *z*-scored F before odor application. Neurons from *n* = 9 flies were pooled and sorted by their activity in corresponding trials. **E**, Overlap between sensorimotor neurons (any of the four sensorimotor and anti-sensorimotor types) and state neurons (walking- or non-walking-state) in the LH and SNP. Values are percentages of all LH and SNP neurons (mean ± s.e.m., *n* = 9 flies).

**Supplementary Figure 6.**
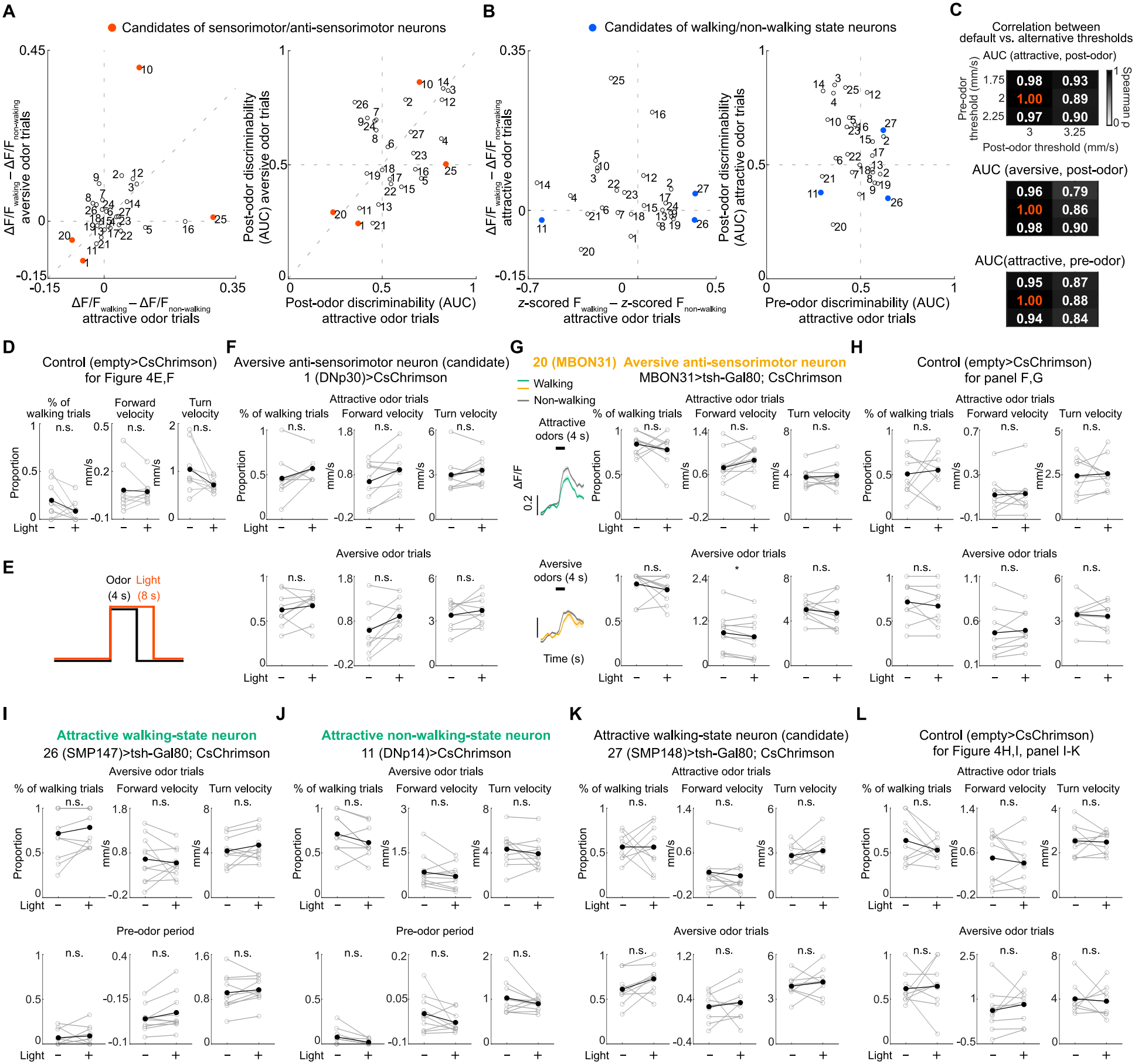
Additional results of screening and optogenetic experiments. **A**, Left: the difference in ΔF/F of walking and non-walking trials is compared between attractive odor (x-axis) and aversive odor (y-axis) trials. Right: the discriminability (AUC) between walking and non-walking trials based on odor responses (ΔF/F) is compared between attractive odor (x-axis) and aversive odor (y-axis) trials. Each dot represents one of the 27 screened neuron types. Red dots represent the candidate sensorimotor/anti-sensorimotor neurons. **B**, Left: the difference in *z*-scored F of walking and non-walking trials (x-axis) is compared with the difference in odor responses (ΔF/F) of walking and non-walking trials (y-axis). The data are from attractive odor trials. Right: the discriminability (AUC) between walking and non-walking trials based on pre-odor activity (*z*-scored F, x-axis) is compared with that based on odor responses (ΔF/F, y-axis). The data are from attractive odor trials. Blue dot represents the candidate attractive walking and non-walking state neurons. **C**, Spearman correlation between rankings of screened genetic lines obtained with the default thresholds (2.0 mm/s pre-odor, 3.0 mm/s post-odor) and with each alternative combination. Lines were ranked by AUC for attractive odor trials (post-odor), aversive odor trials (post-odor) and attractive odor trials (pre-odor). Alternative thresholds were chosen within the range where no line was excluded from the analysis. The default threshold combination is shown in red. **D**, Percentage of walking trials, forward velocity, and turning speed in light-off and light-on trials for empty split-GAL4>CsChrimson control line. **E**, Schematics representing the time course of optogenetic stimulation and odor application for experiment in (F–H). **F–H**, Percentage of walking trials, forward velocity, and turning speed in light-off and light-on trials in DNp30>CsChrimson (F), MBON31>tsh-Gal80; CsChrimson (G), and empty split-GAL4>CsChrimson control lines (H) in attractive (top) and aversive (bottom) odor trials. Traces in (G) represent an average neural activity (ΔF/F) in each of the four trial types. Solid lines and shaded regions represent mean and s.e.m. **I,J**, Percentage of walking trials, forward velocity, and turning speed in light-off and light-on trials in SMP147>tsh-Gal80; CsChrimson (I) and DNp14>CsChrimson lines (J) in aversive odor trials (top) and pre-odor period (bottom). **K,L**, Percentage of walking trials, forward velocity, and turning speed in light-off and light-on trials in SMP148>tsh-Gal80; CsChrimson (K) and empty split-GAL4>CsChrimson control lines (L) in attractive (top) and aversive (bottom) odor trials. One-tailed paired *t*-test with Holm correction, two-tailed for controls; \**P* < 0.05. See Supplementary Table 3 for exact statistics.

**Supplementary Figure 7.**
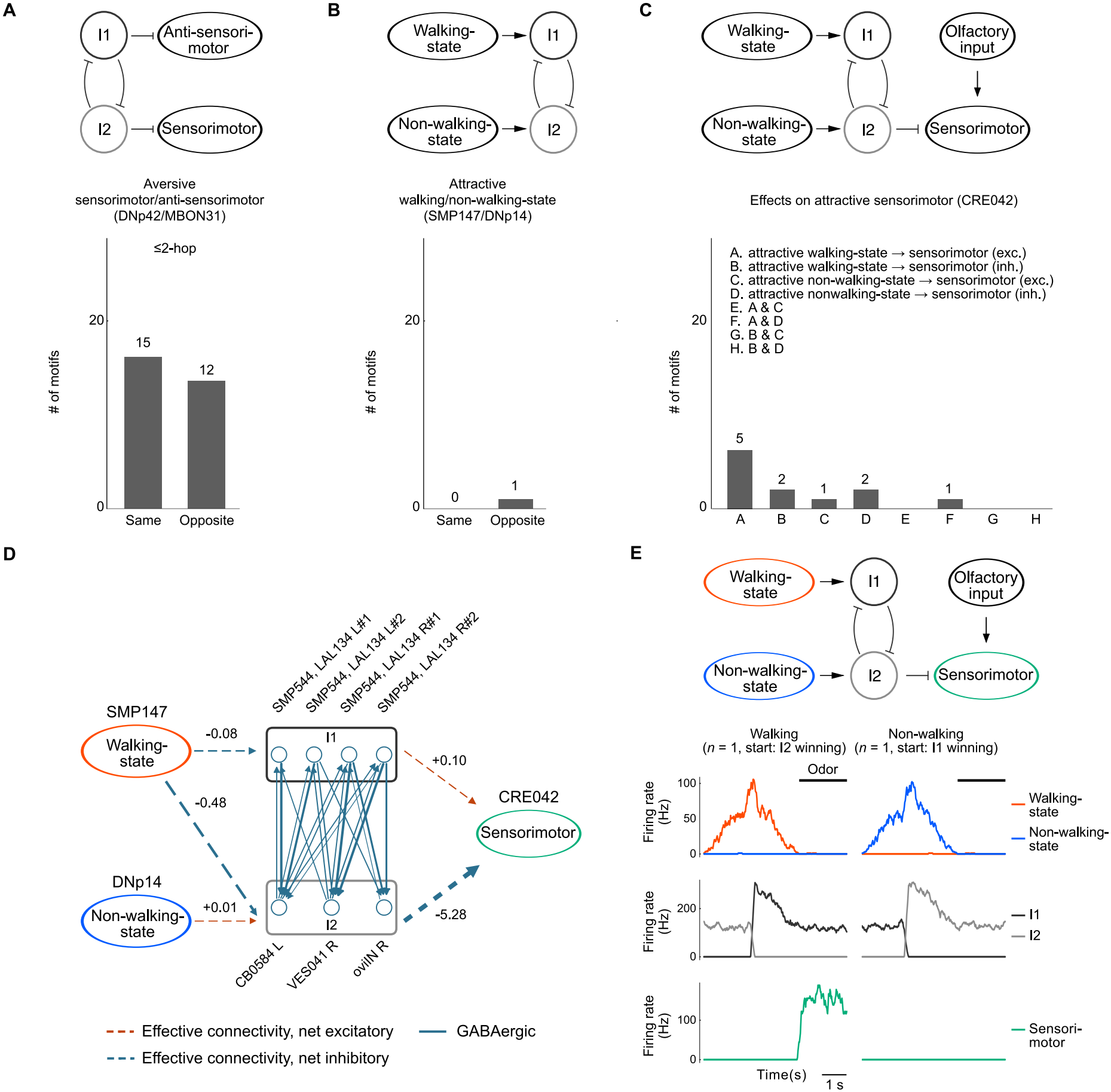
Additional analyses of flip-flop motifs and the integrated model. **A**, Counts of motifs in which the net effects of the flip-flop circuit on DNp42 and MBON31 have the same or opposite signs. Motifs with opposite signs are consistent with experimental findings that DNp42 and MBON31 show the opposite properties. **B**, Counts of motifs in which the net effects exerted by SMP147 and DNp14 on the flip-flop circuit have the same or opposite signs. Motifs with opposite signs are consistent with experimental findings that SMP147 and DNp14 show the opposite properties. **C**, Counts of motifs classified according to whether the net effect of attractive walking-state (SMP147) or non-walking-state (DNp14) neuron on CRE042, mediated by the flip-flop circuit, is excitatory or inhibitory. The first four bars show motif counts classified separately by the effect of SMP147 or DNp14, whereas the final four bars show counts for each joint combination of their effects. Motifs in F are consistent with experimental findings that SMP147 and CRE042 show the same properties whereas DNp14 and CRE042 show the opposite properties. **D**, Representative flip-flop motif linking the walking-state neuron SMP147 and the non-walking-state neuron DNp14 to the sensorimotor neuron CRE042, corresponding to F in panel (C). Neurons assigned to the two flip-flop pools, I1 and I2, are enclosed in separate rounded rectangles. Solid edges denote GABAergic connections with at least five synapses between neurons belonging to opposing pools. No within-pool connection reached this threshold. Dashed arrows denote the signed di-synaptic effective couplings from SMP147 and DNp14 to the indicated flip-flop pools and from each pool to CRE042 (see Methods). The arrows are labelled with the corresponding coupling strengths and colored according to their signs. SMP147 inhibits I2 more strongly than I1 (−0.48 versus −0.08, in units of 10^−3^), whereas DNp14 weakly excites I2 (+0.01). In turn, I2 strongly inhibits CRE042, whereas I1 weakly excites it (−5.28 versus +0.10). Consequently, the dominant SMP147–I2–CRE042 route is disinhibitory, giving SMP147 a net excitatory effect on CRE042, whereas excitation of I2 by DNp14 gives DNp14 a net inhibitory effect on CRE042. **E**, Representative single-trial trajectories of the integrated model shown in Figure 5H,I. A non-walking-state neuron that excites I2 was added to the model. In the non-walking condition, the network was initialized with I1 as the winning pool, and the non-walking-state neuron was driven in the same manner as the walking-state neuron in the walking condition. In the walking condition, the network was initialized with I2 as the winning pool. The resulting flip-flop dynamics suppress the odor-evoked response of sensorimotor neurons in the non-walking condition but permit it in the walking condition. All other model parameters and simulation conditions are matched with those in Figure 5I.

**Supplementary Figure 8.**
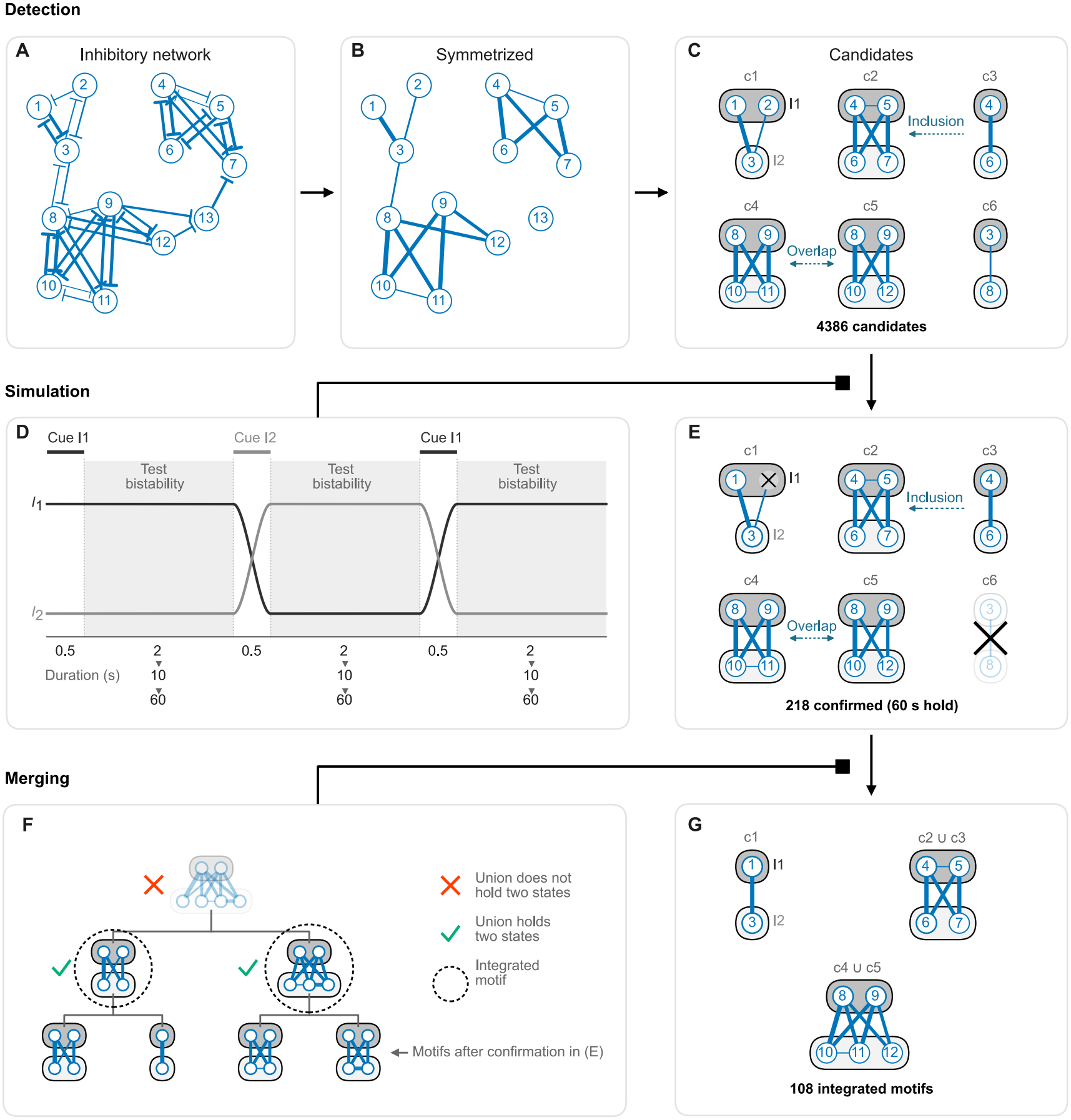
A pipeline for identifying mutually-inhibitory flip-flop motifs. The processes of detection, simulation and merging of motifs are explained using a cartoon of a network comprising inhibitory neurons. Details are provided in Methods. Numbers 1-13 in blue represent individual neurons. **A**, Detection started from identifying the inhibitory (GABAergic) subnetwork of the connectome. Line width indicates synaptic weight. **B**, Each reciprocal pair of directed edges was replaced by a single undirected edge weighted by the geometric mean of the two directions, after which unidirectional pairs left no edge (e.g. neuron 13). **C**, Candidate motifs (c1–c6) are obtained by spectral bipartition (see Methods), which split the network into two pools (I1 (dark gray) or I2 (light gray)) that inhibited each other more than themselves. Candidates could contain or overlap with another, and were merged at the last stage (F,G). **D**, Each candidate flip-flop motif was simulated as a spiking network and tested if they exhibit bistability. A cue excited one pool and inhibited the other for 0.5 s, after which the cued pool had to stay active alone over the following interval (shaded), first for 2 s and then 10 and 60 s. **E**, Candidates that failed to pass this test were rejected (c6), and neurons not required for bistability were also pruned (neuron 2 of c1). **F**, Overlapping motifs were merged, and every union was tested for bistability again as in (D). The largest union that still held two states was assigned as integrated motifs (dashed circle). **G**, The 108 integrated motifs that remained were used for all later analyses.

**Supplementary Table 1.** Biophysical parameters of the spiking model.

| Symbol | Meaning | Value |
|---|---|---|
| *Shared COBA-LIF neuron* |  |  |
| *g<sub>L</sub>*, *C<sub>m</sub>* | leak conductance / capacitance | 1 nS, 10 pF (*τ<sub>m</sub>* = 10 ms) |
| *E<sub>L</sub>*, *V*<sub>th</sub>, *V<sub>r</sub>* | leak / threshold / reset potential | −65, −40, −55 mV |
| *E<sub>E</sub>*, *E<sub>I</sub>* | synaptic reversal potential | 0, −75 mV |
| *τ<sub>E</sub>*, *τ<sub>I</sub>* | decay time scale of conductance | 5, 10 ms |
| *q<sub>E</sub>*, *q<sub>I</sub>* | synaptic peak conductances | 0.055, 0.10 nS |
| *τ*<sub>ref</sub> | refractory period | 2 ms |
| *dt* | integration step (forward Euler) | 0.1 ms |
| *External drive in the screen* (the integrated model’s is in Supplementary Table 2) |  |  |
| *n*<sub>ext</sub> | external excitatory synapses per neuron | 600 |
| *r*<sub>bg</sub><sup>*E*</sup> | external excitatory rate (fixed) | 2 Hz |
| *g*<sub>tonic</sub> | tonic excitatory conductance | 0.45 nS |

**Supplementary Table 2.** Parameters of the integrated model. Median corresponds to the median over the 108 verified flip-flop units; Used corresponds to the rounded value taken, except for those noted below. *n_I_* = 3 neurons per flip-flop pool were used to increase the stability of flip-flop dynamics. *n*_state_ = 5 state neurons were used to switch the flip-flop state with a moderate firing rate of each state neuron. The background rates *r_I_*_←ext_ and *r*_ST,SM←ext_ were fitted to reproduce expected dynamics of state, sensorimotor, and *I*_1_/*I*_2_ neurons.

| Symbol | Meaning | Connectome | Used |
|---|---|---|---|
| *Integrated minimal model* (biophysics as in Supplementary Table 1) |  |  |  |
| *n*<sub>*I*</sub> | neurons in each flip-flop pool | 1–6 | 3 |
| *n*<sub>state</sub> | relay neurons onto a pool | 1–9 | 5 |
| *n*<sub>*I*←ext</sub> | external presynaptic neurons of a pool neuron | 31–3176 | 200 |
| *n*<sub>ST,SM←ext</sub> | external presynaptic neurons of an ST/SM neuron | 206–804 | 500 |
| *n*<sub>odor</sub> | intermediates carrying odor onto SM | 17–245 | 35 |
| *c*<sub>*I*<sub>1</sub>←*I*<sub>2</sub></sub> = *c*<sub>*I*<sub>2</sub>←*I*<sub>1</sub></sub> | cross-inhibition, from one neuron onto one neuron | 1–534 | 20 |
| *c*<sub>*I*<sub>1</sub>←state</sub> | synapses from one relay onto one neuron of *I*<sub>1</sub> | 5–42 | 15 |
| *c*<sub>SM←*I*<sub>2</sub></sub> | inhibition onto SM | — | 30 |
| *c*<sub>*I*←ext</sub> | synapses from one external neuron, pool | 1.3–22.8 | 6 |
| *c*<sub>ST,SM←ext</sub> | synapses from one external neuron, ST/SM | 3.4–8.9 | 5 |
| *c*<sub>SM←odor</sub> | synapses from one odor intermediate onto SM | 5–69 | 10 |
| *r*<sub>*I*←ext</sub> | baseline rate of the external neurons, pool | — | 3 Hz |
| *r*<sub>ST,SM←ext</sub> | baseline rate of the external neurons, ST/SM | — | 0.24 Hz |
| *r*<sub>SM←odor</sub> | odor onto SM (phasic) | — | 10 Hz |

**Supplementary Table 3 (separate file)**

Statistical summary of all tests. For paired *t*-tests, the mean difference is condition minus reference (e.g. light-on − light-off, actual − shuffled, SMP or SLP − LH, same type − different types) with its two-sided 95% confidence interval, and the effect size is Cohen’s d_z_ (mean of the paired differences divided by their standard deviation). For one-tailed tests, *P* is one-sided and the two-sided *P* is shown in parentheses for reference. Adjusted *P* values are Holm–Bonferroni corrected within the indicated family. For permutation tests (Figure 3C,D), empirical *P* = (*k* + 1)/(*N* + 1) with *N* = 10,000 shuffles; z vs null is the observed value minus the mean of the null distribution divided by its standard deviation. For Figure 3D, values are shown at the frame with the largest deviation of the fly-averaged AUC from 0.5 (peak frame; mean ± s.e.m. across flies); trial t is omitted because it overlaps the window used to select the neurons.

## References

1. Renart, A. & Machens, C. K. Variability in neural activity and behavior. Curr. Opin. Neurobiol. 25, 211–220 (2014).

2. McCormick, D. A., Nestvogel, D. B. & He, B. J. Neuromodulation of brain state and behavior. Annu. Rev. Neurosci. 43, 391–415 (2020).

3. Waschke, L., Kloosterman, N. A., Obleser, J. & Garrett, D. D. Behavior needs neural variability. Neuron 109, 751–766 (2021).

4. Tao, L. & Bhandawat, V. Mechanisms of variability underlying odor-guided locomotion. Front. Behav. Neurosci. 16, 871884 (2022).

5. Poulet, J. F. A. & Crochet, S. The cortical states of wakefulness. Front. Syst. Neurosci. 12, 64 (2018).

6. Parker, P. R. L., Brown, M. A., Smear, M. C. & Niell, C. M. Movement-related signals in sensory areas: Roles in natural behavior. Trends Neurosci. 43, 581–595 (2020).

7. Avitan, L. & Stringer, C. Not so spontaneous: Multi-dimensional representations of behaviors and context in sensory areas. Neuron 110, 3064–3075 (2022).

8. Flavell, S. W., Gogolla, N., Lovett-Barron, M. & Zelikowsky, M. The emergence and influence of internal states. Neuron 110, 2545–2570 (2022).

9. Greene, A. S., Horien, C., Barson, D., Scheinost, D. & Constable, R. T. Why is everyone talking about brain state? Trends Neurosci. 46, 508–524 (2023).

10. Kawato, M. Internal models for motor control and trajectory planning. Curr. Opin. Neurobiol. 9, 718–727 (1999).

11. Andersen, R. A. & Buneo, C. A. Intentional maps in posterior parietal cortex. Annu. Rev. Neurosci. 25, 189–220 (2002).

12. Wolpert, D. M., Diedrichsen, J. & Flanagan, J. R. Principles of sensorimotor learning. Nat. Rev. Neurosci. 12, 739–751 (2011).

13. Basso, M. A. & May, P. J. Circuits for action and cognition: A view from the superior colliculus. Annu. Rev. Vis. Sci. 3, 197–226 (2017).

14. Aso, Y. et al. Neural circuit mechanisms for transforming learned olfactory valences into wind-oriented movement. eLife 12, e85756 (2023).

15. Semmelhack, J. L. & Wang, J. W. Select *Drosophila* glomeruli mediate innate olfactory attraction and aversion. Nature 459, 218–223 (2009).

16. Knaden, M., Strutz, A., Ahsan, J., Sachse, S. & Hansson, B. S. Spatial representation of odorant valence in an insect brain. Cell Rep. 1, 392–399 (2012).

17. Badel, L., Ohta, K., Tsuchimoto, Y. & Kazama, H. Decoding of context-dependent olfactory behavior in *Drosophila*. Neuron 91, 155–167 (2016).

18. Root, C. M., Ko, K. I., Jafari, A. & Wang, J. W. Presynaptic facilitation by neuropeptide signaling mediates odor-driven food search. Cell 145, 133–144 (2011).

19. Beshel, J. & Zhong, Y. Graded encoding of food odor value in the *Drosophila* brain. J. Neurosci. 33, 15693–15704 (2013).

20. Bräcker, L. B. et al. Essential role of the mushroom body in context-dependent CO₂ avoidance in *Drosophila*. Curr. Biol. 23, 1228–1234 (2013).

21. Ko, K. I. et al. Starvation promotes concerted modulation of appetitive olfactory behavior via parallel neuromodulatory circuits. eLife 4, e08298 (2015).

22. French, A. S., Geissmann, Q., Beckwith, E. J. & Gilestro, G. F. Sensory processing during sleep in *Drosophila melanogaster*. Nature 598, 479–482 (2021).

23. Kirszenblat, L., Someya, M. & Kazama, H. Sleep promotes aversive value coding in *Drosophila*. Nat. Neurosci. (in press).

24. Dolan, M.-J. et al. Neurogenetic dissection of the *Drosophila* lateral horn reveals major outputs, diverse behavioural functions, and interactions with the mushroom body. eLife 8, e43079 (2019).

25. Bates, A. S. et al. Complete connectomic reconstruction of olfactory projection neurons in the fly brain. Curr. Biol. 30, 3183–3199.e6 (2020).

26. Schlegel, P. et al. Information flow, cell types and stereotypy in a full olfactory connectome. eLife 10, e66018 (2021).

27. Endo, K., Tsuchimoto, Y. & Kazama, H. Synthesis of conserved odor object representations in a random, divergent-convergent network. Neuron 108, 367–381.e5 (2020).

28. Schaffer, E. S. et al. The spatial and temporal structure of neural activity across the fly brain. Nat. Commun. 14, 5572 (2023).

29. Yang, J.-Y. et al. Restructuring of olfactory representations in the fly brain around odor relationships in natural sources. Preprint at 10.1101/2023.02.15.528627 (2023).

30. Someya, M., Liu, K.-Y., Ohta, K. & Kazama, H. Distinct circuit motifs evaluate opposing innate values of odors. Cell 188, 6892–6906.e22 (2025).

31. Lizbinski, K. M., Ellison, K. J., Sancer, G., Mao, H. X. & Jeanne, J. M. Sensory processing reformats odor coding around valence and dynamics. Preprint at 10.1101/2025.11.08.687380 (2025).

32. Ito, K. et al. A systematic nomenclature for the insect brain. Neuron 81, 755–765 (2014).

33. Namiki, S., Iwabuchi, S., Pansopha Kono, P. & Kanzaki, R. Information flow through neural circuits for pheromone orientation. Nat. Commun. 5, 5919 (2014).

34. Namiki, S. & Kanzaki, R. Comparative neuroanatomy of the lateral accessory lobe in the insect brain. Front. Physiol. 7, 244 (2016).

35. Chen, T.-W. et al. Ultrasensitive fluorescent proteins for imaging neuronal activity. Nature 499, 295–300 (2013).

36. Patterson, G. H. & Lippincott-Schwartz, J. A photoactivatable GFP for selective photolabeling of proteins and cells. Science 297, 1873–1877 (2002).

37. Ruta, V. et al. A dimorphic pheromone circuit in *Drosophila* from sensory input to descending output. Nature 468, 686–690 (2010).

38. Scheffer, L. K. et al. A connectome and analysis of the adult *Drosophila* central brain. eLife 9, e57443 (2020).

39. Arieli, A., Sterkin, A., Grinvald, A. & Aertsen, A. Dynamics of ongoing activity: explanation of the large variability in evoked cortical responses. Science 273, 1868–1871 (1996).

40. Supèr, H., van der Togt, C., Spekreijse, H. & Lamme, V. A. F. Internal state of monkey primary visual cortex (V1) predicts figure-ground perception. J. Neurosci. 23, 3407–3414 (2003).

41. Fontanini, A. & Katz, D. B. Behavioral states, network states, and sensory response variability. J. Neurophysiol. 100, 1160–1168 (2008).

42. Sadaghiani, S., Hesselmann, G., Friston, K. J. & Kleinschmidt, A. The relation of ongoing brain activity, evoked neural responses, and cognition. Front. Syst. Neurosci. 4, 20 (2010).

43. Moore, T. & Fallah, M. Control of eye movements and spatial attention. Proc. Natl. Acad. Sci. U. S. A. 98, 1273–1276 (2001).

44. Moore, T. & Armstrong, K. M. Selective gating of visual signals by microstimulation of frontal cortex. Nature 421, 370–373 (2003).

45. Romei, V., Gross, J. & Thut, G. On the role of prestimulus alpha rhythms over occipito-parietal areas in visual input regulation: correlation or causation? J. Neurosci. 30, 8692–8697 (2010).

46. Huoviala, P. et al. Neural circuit basis of aversive odour processing in *Drosophila* from sensory input to descending output. Preprint at 10.1101/394403 (2018).

47. Klapoetke, N. C. et al. Independent optical excitation of distinct neural populations. Nat. Methods 11, 338–346 (2014).

48. Dorkenwald, S. et al. Neuronal wiring diagram of an adult brain. Nature 634, 124–138 (2024).

49. Kravitz, A. V. et al. Regulation of parkinsonian motor behaviours by optogenetic control of basal ganglia circuitry. Nature 466, 622–626 (2010).

50. Zagha, E., Ge, X. & McCormick, D. A. Competing neural ensembles in motor cortex gate goal-directed motor output. Neuron 88, 565–577 (2015).

51. Li, B., Nguyen, T. P., Ma, C. & Dan, Y. Inhibition of impulsive action by projection-defined prefrontal pyramidal neurons. Proc. Natl. Acad. Sci. U. S. A. 117, 17278–17287 (2020).

52. Zolin, A. et al. Context-dependent representations of movement in *Drosophila* dopaminergic reinforcement pathways. Nat. Neurosci. 24, 1555–1566 (2021).

53. Wen, X. et al. A dopamine circuit regulates locomotor initiation and persistence in *Drosophila*. Preprint at 10.1101/2025.11.18.689052 (2025).

54. Kim, S. M., Su, C.-Y. & Wang, J. W. Neuromodulation of innate behaviors in *Drosophila*. Annu. Rev. Neurosci. 40, 327–348 (2017).

55. Grunwald Kadow, I. C. State-dependent plasticity of innate behavior in fruit flies. Curr. Opin. Neurobiol. 54, 60–65 (2019).

56. Mao, Z. & Davis, R. L. Eight different types of dopaminergic neurons innervate the *Drosophila* mushroom body neuropil: anatomical and physiological heterogeneity. Front. Neural Circuits 3, 5 (2009).

57. Aso, Y. et al. The neuronal architecture of the mushroom body provides a logic for associative learning. eLife 3, e04577 (2014).

58. Marquis, M. & Wilson, R. I. Locomotor and olfactory responses in dopamine neurons of the *Drosophila* superior-lateral brain. Curr. Biol. 32, 5406–5414.e5 (2022).

59. Deng, B. et al. Chemoconnectomics: Mapping chemical transmission in *Drosophila*. Neuron 101, 876–893.e4 (2019).

60. Kondo, S. et al. Neurochemical organization of the *Drosophila* brain visualized by endogenously tagged neurotransmitter receptors. Cell Rep. 30, 284–297.e5 (2020).

61. Zucker-Scharff, I. et al. Unique neural activity states predict action selection in response to visual threat. Curr. Biol. 36, 4606–4618.e3 (2026).

62. Frechter, S. et al. Functional and anatomical specificity in a higher olfactory centre. eLife 8, e44590 (2019).

63. Averbeck, B. B., Latham, P. E. & Pouget, A. Neural correlations, population coding and computation. Nat. Rev. Neurosci. 7, 358–366 (2006).

64. Usrey, W. M. & Reid, R. C. Synchronous activity in the visual system. Annu. Rev. Physiol. 61, 435–456 (1999).

65. Salinas, E. & Sejnowski, T. J. Correlated neuronal activity and the flow of neural information. Nat. Rev. Neurosci. 2, 539–550 (2001).

66. Kazama, H. & Wilson, R. I. Origins of correlated activity in an olfactory circuit. Nat. Neurosci. 12, 1136–1144 (2009).

67. Kohn, A., Coen-Cagli, R., Kanitscheider, I. & Pouget, A. Correlations and neuronal population information. Annu. Rev. Neurosci. 39, 237–256 (2016).

68. Hulse, B. K. et al. A connectome of the *Drosophila* central complex reveals network motifs suitable for flexible navigation and context-dependent action selection. eLife 10, e66039 (2021).

69. Aso, Y. et al. Mushroom body output neurons encode valence and guide memory-based action selection in *Drosophila*. eLife 3, e04580 (2014).

70. Machens, C. K., Romo, R. & Brody, C. D. Flexible control of mutual inhibition: a neural model of two-interval discrimination. Science 307, 1121–1124 (2005).

71. Wang, X. J. Synaptic basis of cortical persistent activity: the importance of NMDA receptors to working memory. J. Neurosci. 19, 9587–9603 (1999).

72. Shu, Y., Hasenstaub, A. & McCormick, D. A. Turning on and off recurrent balanced cortical activity. Nature 423, 288–293 (2003).

73. Kim, S. S., Rouault, H., Druckmann, S. & Jayaraman, V. Ring attractor dynamics in the *Drosophila* central brain. Science 356, 849–853 (2017).

74. Turner-Evans, D. B. et al. The neuroanatomical ultrastructure and function of a biological ring attractor. Neuron 108, 145–163.e10 (2020).

75. Lanz, A. J., Kathman, N. D., Hao, E., Ermentrout, B. & Nagel, K. I. A split attractor design for rapidly writing a navigational goal. Nature 660, 168–179 (2026).

76. Moore, R. J. D. et al. FicTrac: a visual method for tracking spherical motion and generating fictive animal paths. J. Neurosci. Methods 225, 106–119 (2014).

77. Pachitariu, M. et al. Suite2p: beyond 10,000 neurons with standard two-photon microscopy. Preprint at 10.1101/061507 (2016).

78. Avants, B. B., Epstein, C. L., Grossman, M. & Gee, J. C. Symmetric diffeomorphic image registration with cross-correlation: evaluating automated labeling of elderly and neurodegenerative brain. Med. Image Anal. 12, 26–41 (2008).

79. Stringer, C., Wang, T., Michaelos, M. & Pachitariu, M. Cellpose: a generalist algorithm for cellular segmentation. Nat. Methods 18, 100–106 (2021).

80. Storey, J. D. A direct approach to false discovery rates. J. R. Stat. Soc. Series B Stat. Methodol. 64, 479–498 (2002).

81. Schlegel, P. et al. Whole-brain annotation and multi-connectome cell typing of *Drosophila*. Nature 634, 139–152 (2024).

82. Zheng, Z. et al. A complete electron microscopy volume of the brain of adult *Drosophila melanogaster*. Cell 174, 730–743.e22 (2018).

83. Heinrich, L., Funke, J., Pape, C., Nunez-Iglesias, J. & Saalfeld, S. in Medical Image Computing and Computer Assisted Intervention – MICCAI 2018 317–325 (Springer International Publishing, 2018).

84. Buhmann, J. et al. Automatic detection of synaptic partners in a whole-brain *Drosophila* electron microscopy data set. Nat. Methods 18, 771–774 (2021).

85. Matsliah, A. et al. Neuronal parts list and wiring diagram for a visual system. Nature 634, 166–180 (2024).

86. Eckstein, N. et al. Neurotransmitter classification from electron microscopy images at synaptic sites in *Drosophila melanogaster*. Cell 187, 2574–2594.e23 (2024).

87. Liu, T. X., Davoudian, P. A., Lizbinski, K. M. & Jeanne, J. M. Connectomic features underlying diverse synaptic connection strengths and subcellular computation. Curr. Biol. 32, 559–569.e5 (2022).

88. Wilson, R. I. & Laurent, G. Role of GABAergic inhibition in shaping odor-evoked spatiotemporal patterns in the *Drosophila* antennal lobe. J. Neurosci. 25, 9069–9079 (2005).

89. Su, H. & O’Dowd, D. K. Fast synaptic currents in *Drosophila* mushroom body Kenyon cells are mediated by alpha-bungarotoxin-sensitive nicotinic acetylcholine receptors and picrotoxin-sensitive GABA receptors. J. Neurosci. 23, 9246–9253 (2003).

90. Karp, R. M. in Complexity of Computer Computations (eds Miller, R. E. & Thatcher, J. W.) 85–103 (Plenum Press, 1972).

91. Chance, F. S., Abbott, L. F. & Reyes, A. D. Gain modulation from background synaptic input. Neuron 35, 773–782 (2002).

92. Destexhe, A., Rudolph, M. & Paré, D. The high-conductance state of neocortical neurons in vivo. Nat. Rev. Neurosci. 4, 739–751 (2003).

93. Carandini, M. & Heeger, D. J. Normalization as a canonical neural computation. Nat. Rev. Neurosci. 13, 51–62 (2012).

94. Mohar, B. & Poljak, S. in Combinatorial and Graph-Theoretical Problems in Linear Algebra 107–151 (Springer, 1993).

95. Liu, S. Multi-way dual Cheeger constants and spectral bounds of graphs. Adv. Math. (N. Y.) 268, 306–338 (2015).

96. Kato, A., Ohta, K., Okanoya, K. & Kazama, H. Dopaminergic neurons dynamically update sensory values during olfactory maneuver. Cell Rep. 42, 113122 (2023).

97. Namiki, S., Dickinson, M. H., Wong, A. M., Korff, W. & Card, G. M. The functional organization of descending sensory-motor pathways in *Drosophila*. eLife 7, e34272 (2018).

98. Meissner, G. W. et al. A split-GAL4 driver line resource for *Drosophila* neuron types. eLife 13, RP98405 (2025).

99. Matheson, A. M. M. et al. A neural circuit for wind-guided olfactory navigation. Nat. Commun. 13, 4613 (2022).

100. Rubin, G. M. & Aso, Y. New genetic tools for mushroom body output neurons in *Drosophila*. eLife 12, RP90523 (2024).

